# Structural changes in the human mitochondrial transporter ABCB10 under turnover and transport conditions revealed by infrared difference spectroscopy

**DOI:** 10.64898/2026.12.07.771356

**Authors:** Corinna Strothenke, Henry Bockhorn, Ricarda Künne, Till Rudack, Tilman Kottke

## Abstract

The human transporter ABCB10 is expressed in the inner membrane of mitochondria and has recently been shown to protect against oxidative stress by exporting biliverdin after reaction of bilirubin with reactive oxygen species. Structures of the inward-facing conformation prior to transport have been solved but a structure of the outward-facing conformation was not accessible. We investigated ABCB10 in membrane fragments using perfusion-induced IR difference spectroscopy by adding ATP and biliverdin to simultaneously access ATP conversion as well as structural changes in protein and in lipids. For comparison, we studied the soluble nucleotide binding domain (NBD) by photolysis of caged ATP. Addition of ATP to full-length ABCB10 leads to a response in β-sheet signal at 1624 cm^-1^ which is assigned to ATP binding as well as NBD dimerization and is enhanced at 37 °C. Moreover, prominent helical changes are observed at 1656 cm^-1^ supporting a kinking response previously proposed for ABCB1. We observed bound phosphate in the steady state, which indicates that product release after turnover is slow. Lipid tails but not head groups respond to ATP hydrolysis, which is interpreted as an increase in lipid dynamics around the transporter. Addition of biliverdin for transport conditions leads to additional negative protein signals assigned to substrate binding. We attribute the absence of positive biliverdin signals to a fast release of substrate after transport. Accordingly, we resolved structural changes accompanying the futile and transport cycles of ABCB10 under ambient conditions in a near-native lipid environment.

## 1. Introduction

Oxidative stress in mitochondria is caused by reactive oxygen species (ROS), which are mainly produced in the respiratory chain and by free heme [1,2]. Numerous mechanisms have evolved to mitigate the stress caused by ROS and to regulate ROS levels. Recently, it has been shown that an important protection mechanism in mitochondria is governed by the ABC transporter ABCB10 (ABC-me, mABC2, ABCBA), which exports the heme metabolite biliverdin after reaction of bilirubin with ROS (Fig. 1) [3,4]. ABCB10 is located in the inner mitochondrial membrane of all human tissues with increased levels in in bone marrow and in erythroid tissue of embryos and adults [5,6]. In addition to its function in ROS regulation, ABCB10 plays an essential role in heme biosynthesis and in the differentiation of erythrocytes, as knockout mice die during gestation [7].

**Fig. 1.**
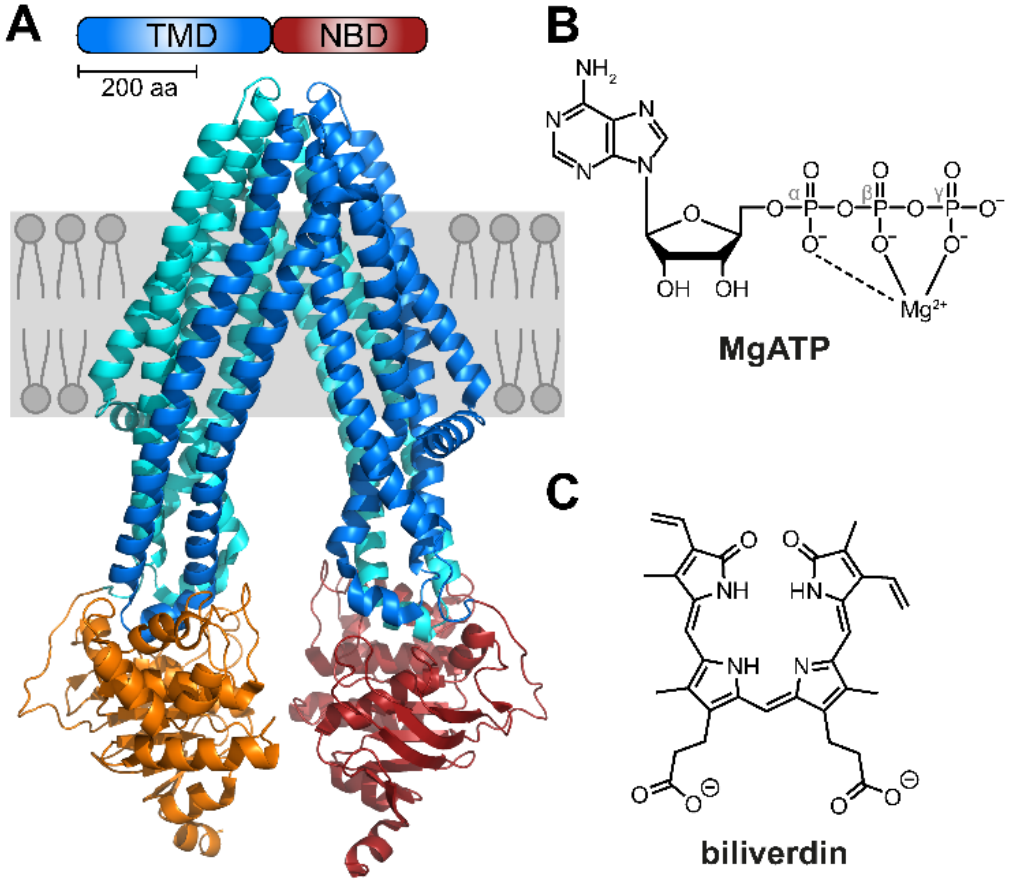
Structure and substrates of the mitochondrial transporter ABCB10. (A) ABCB10 consists of the N-terminal transmembrane domain (TMD) and the C-terminal nucleotide binding domain (NBD). The transporter functions as a homodimer embedded in the inner mitochondrial membrane (PDB code: 3ZDQ). (B) The two NBDs of the homodimer bind two ATP in complex with Mg^2+^ (MgATP) at the interface and hydrolyze ATP to fuel transport. (C) ABCB10 exports biliverdin as substrate to protect mitochondria against oxidative stress.

ABC transporters are one of the largest and most ancient class of membrane proteins. A wide range of functions has been identified for the 48 different human ABC transporters, which explains their high medical relevance. Dysfunctions in ABC transporters can lead to failure-associated diseases like anemia, retinal degradation or cystic fibrosis [8]. Moreover, transporters like ABCB1 (P-glycoprotein 1, multidrug resistance protein 1), ABCC1 and ABCG2 play important roles in drug delivery, especially across the blood-brain barrier, and contribute significantly to multidrug resistance during cancer therapy [9]. While many studies have been conducted on human ABC transporters [10,11], the three mitochondrial ABC transporters remain relatively unexplored.

ABC transporters use the hydrolysis of ATP for the active transport of substrates across membranes. They consist of two nucleotide binding domains (NBDs), to which ATP in complex with Mg^2+^ (MgATP) is bound, and two transmembrane domains (TMDs) consisting of six membrane-spanning α-helices in most eukaryotic transporters like ABCB10 (Fig. 1) [10,12]. Eukaryotic ABC transporters either exist as one polypeptide chain or, as in the case of ABCB10, as dimerizing half-transporters with one NBD and one TMD. During the transport cycle, the NBDs dimerize induced by ATP binding [13] and the transporter switches from an inward- to an outward-facing conformation whereby the substrate is transported across the membrane [10]. In the absence of the substrate, ATP is hydrolyzed without transport, which is called a futile cycle. The exact sequence of conformational changes and the question of whether they are caused by ATP binding or by hydrolysis remain unclear. Moreover, the post-hydrolysis state is assumed to be a dimer with ATP/ADP bound, but is difficult to study.

Structures of ABCB10 have been solved by crystallography and cryo-electron microscopy (cryo-EM) in the apo form as well as with nucleotide and with biliverdin bound [14,15]. What is missing is that yet, no structure of ABCB10 has been solved in the outward-facing conformation. Recently, it has been shown that ATPase activity and NBD dimerization in ABCB10 are increased at physiological temperature and are dependent on the size of lipid nanodiscs [16,17]. Moreover, the lipid composition has been demonstrated to have an influence on ABCB10 activity, in particular cardiolipin and cholesterol [14,18]. These experiments highlight the importance of near-native conditions to study the physiological behavior of ABCB10. Thus, our aim was to access the outward-facing conformation by measurements under transport conditions in a near-native environment.

IR difference spectroscopy is a powerful tool to study the mechanisms of membrane proteins because it can be applied non-invasively, under ambient conditions and in a near-native environment [19,20]. IR difference spectroscopy is sensitive to changes in protein secondary structure, to lipid reconfigurations and to enzymatic conversions like ATP turnover [21–24]. In particular, the attenuated total reflection (ATR) technique is beneficial for the study of membrane proteins, because proteins in a lipid bilayer can be concentrated at the nonpolar surface of the internal reflection element (IRE) and studied with minimal interference from the bulk solution. FTIR spectroscopy has already been successfully applied to ABC transporters. ATR-FTIR spectroscopy provided first evidence for the helical structure of the TMD of ABC transporters [25]. The lipid composition has been demonstrated to affect the orientation of the transmembrane helices and thereby the transport activity of the bacterial ABC transporter HorA [26]. Moreover, marker bands and time constants have been successfully determined for ATP binding and hydrolysis in the bacterial ABC transporter MsbA using time-resolved rapid-scan FTIR spectroscopy on the isolated NBD [27] and the full-length transporter in detergent [28].

To follow the activity of a membrane protein by IR difference spectroscopy, its reaction needs to be triggered. Perfusion-induced IR difference spectroscopy can be applied to exchange the buffer above an immobilized sample film on the IRE while recording the changes in IR absorption, as has been successfully demonstrated, for example, on cytochrome *c* oxidase and ATPase [29–32] but not yet on ABC transporters. Accessible perturbations induced by the buffer exchange include the pH value, ion composition and redox potential. Moreover, perfusion can be used to add inhibitors and substrates, like ATP or the allocrite of an ABC transporter. By this procedure, an IR difference spectrum is generated which is selective only for those vibrations that change in response to the perturbation.

Thus, perfusion-induced ATR-FTIR difference spectroscopy enables us to study ABC transporters under turnover conditions. Here, we studied full-length human ABCB10 in a near-native lipid environment by overexpressing the transporter in *E. coli* and extracting membrane fragments. Of note, the membrane composition of *E. coli* cells is similar to the composition of the inner mitochondrial membrane [33]. We resolved both, futile and transport cycles, by adding either MgATP or MgATP/biliverdin, and assigned the signals to ATP hydrolysis, changes in protein secondary structure, and lipid responses. We were able to localize these changes within the transporter by comparison of full-length ABCB10 to the isolated NBD, which was activated by photolysis of caged ATP. Our interpretation is aided by quantum mechanics/molecular mechanics (QM/MM) structural predictions of the NBD dimer with MgATP bound and after hydrolysis.

## 2. Experimental procedures

### 2.1. Protein expression

Full-length human ABCB10 was codon-adapted for *E. coli* and cloned into an pET28a(+) vector (Twist Bioscience) coding for amino acids 152-738 without mitochondrial targeting sequence but with an N-terminal 6xHis-Tag and TEV protease recognition site and a C-terminal StrepII-Tag and was expressed in *E. coli* BL21 (DE3). The NBD of human ABCB10 was cloned into a pET28a(+) vector (Twist Bioscience) coding for amino acids 478-738 with a C582G mutation, an N-terminal 6xHis-Tag and a C-terminal StrepII-Tag and was expressed in *E. coli* SoluBL21 (DE3). The mutation was introduced to prevent covalent dimerization via the surface-exposed cysteine. Cells were grown in double-yeast tryptone (DYT) medium at 37 °C up to OD_600_ = 0.5, upon which the temperature was lowered to 18 °C. At OD_600_ = 0.8, the expression was induced by adding 0.5 mM isopropyl-β-D-1-thiogalactoside. Cells were harvested after 18 h by centrifugation (5,000 g, 4 °C, 20 min, AvantiM JLA-91000, Beckmann Coulter). The cell pellets were stored at −80 °C until further use.

For purification and reconstitution of full-length human ABCB10, amino acids 152-738 without mitochondrial targeting sequence with a C-terminal StrepII-Tag were cloned into an pET29b(+) vector (Twist Bioscience) and ABCB10 was expressed using autoinduction medium based on the findings of Zoghbi *et al.* [17]. Overnight cultures of *E. coli* BL21 (DE3) were grown in DYT medium at 37 °C. The next day, autoinduction medium ZYM-5052 was inoculated with the overnight culture and grown at 20 °C and 120 rpm. Cells were harvested after 42 h and pellets were stored at −80 °C until further use.

### 2.2. Generation of ABCB10 membrane fragments

Membrane fractions were generated following the protocol of Saxberg *et al.* [34]. The cell pellet was resuspended in low-salt buffer (100 mM NaCl, 10 % glycerol, 20 mM Tris/HCl, 1 mM phenylmethylsulphonyl fluoride (PMSF), pH 8.0) and incubated with lysozyme (0.5 mg/mL, Carl Roth) for one hour at 4 °C with rotation. The cell suspension was lyzed using an ultrasonic homogenizer (Branson Sonifier J-1) in an ice-cooled rosette cell with twelve cycles of 30 s sonication and 30 s waiting time. Afterwards, the same volume of high-salt buffer (2 M NaCl, 10 % glycerol, 20 mM Tris/HCl, 1 mM PMSF, pH 8.0) was added and the suspension was centrifuged (6,000 g, 4 °C, 20 min, Multifuge 3 L-R, Heraeus) to remove unlyzed cells. The supernatant with the membrane fractions was isolated and centrifuged again (109,000 g, 4 °C, 1 h, JA-30.50, Beckmann Coulter). The resulting pellet was resuspended in 300 mM NaCl, 10 % glycerol, 20 mM Tris/HCl, 20 mM imidazole, 1 mM PMSF, 0.5 mM tris(2-carboxyethyl) phosphine (TCEP), pH 8.0.

For FTIR measurements, the buffer of the resuspended membrane fractions was exchanged by two cycles of centrifugation (109,000 g, 4 °C, 1 h, JA-30.50, Beckmann Coulter) and resuspension of the pellet in 20 mM Tris/HCl, 100 mM KCl, 10 mM MgCl_2_, pH 7.5. The resulting sample had a concentration of 30 mg/mL. The protein concentration was determined using UV/vis spectroscopy to 10 mg/mL based on the calculated extinction coefficient of ABCB10 disregarding contributions from other proteins, which corresponds to a 1:2 (wt/wt) protein-to-lipid ratio. The ATPase activity of the sample at 20 °C was determined using a malachite green-based ATPase Assay Kit (QuantiChrom^TM^, BioAssay Systems).

### 2.3. Purification of ABCB10 and reconstitution into liposomes from *E. coli* lipid extract

Solubilization of ABCB10 was performed according to the protocol of Saxberg *et al.* [34]. Membrane fragments from the construct expressed with autoinduction medium were prepared in resuspension buffer containing 300 mM NaCl, 10 % glycerol, 20 mM Tris/HCl, 20 mM imidazole, pH 8.0 and Halt^TM^ protease inhibitor cocktail (Thermo Scientific). An equal volume of solubilization buffer containing 300 mM NaCl, 10 % glycerol, 20 mM Tris/HCl, 1 mM PMSF, 1 mM TCEP, 2 wt% n-dodecyl-β-D-maltoside (DDM, biomol), 0.2 wt% cholesteryl hemi-succinate tris salt (CHS, Anatrace), pH 8.0 was added and incubated for 90 min with 35 rpm. Unsolubilized membrane fragments were removed by centrifugation (109,000 g, 4 °C, 45 min, JA-30.50, Beckmann Coulter).

The supernatant containing the solubilized membrane proteins was loaded onto a pre-washed Strep-resin (5 mL, Strep-Tactin Sepharose, iba) and incubated for 2 h at 4 °C with gentle rotation. The applied sample was washed with 5 column volumes (CV) of buffer containing 300 mM NaCl, 10 % glycerol, 20 mM Tris/HCl, 1 mM TCEP, 0.06 wt% DDM, 0.02 wt% CHS and 20 µM biliverdin hydrochloride (Santa Cruz Biotechnology) and then with 10 CV of the same buffer without biliverdin. The protein was eluted with the latter buffer containing 2.5 mM desthiobiotin. The best fractions were pooled, dialyzed against 300 mM NaCl, 10 % glycerol, 20 mM Tris/HCl, 0.009 wt% DDM, 0.003 wt% CHS, pH 8.0 using a dialysis membrane (Membra-Cel™, Roth) with 14 kDa cut-off and concentrated using a filter device (Amicon, Ultra-15) with 50 kDa cut-off. BioBeads (50 mg/mL, Bio-Beads SM-2 Adsorbent Media, Bio-Rad Laboratories) were added to remove excess detergent and the protein was further concentrated to 30 mg/mL using a filter device (Vivaspin 500, Sartorius).

*E. coli* Total Lipid Extract in chloroform (Avanti Polar Lipids) was transferred to a round-bottom flask and the solvent was removed using a rotary evaporator. Lipids were resuspended in 100 mM Tris/HCl, 100 mM KCl, 10 mM MgCl_2_, pH 7.5 to a concentration of 20 mg/mL. After sonification (3 min, 4 °C), six freeze-thaw-cycles in liquid nitrogen and a water bath (65 °C) were conducted. The liposomes were extruded eleven times using a filter membrane (pore size: 400 nm, polycarbonate, Avestin) prior to use.

Reconstitution was performed according to the protocol of Geertsma *et al*. [35]. The lipid suspension was extruded eleven times using a filter membrane (pore size: 400 nm, polycarbonate, Avestin) and glycerol was added to a concentration of 20 % and a lipid concentration of 4 mg/mL. The liposomes were titrated with 10 % Triton X-100 (Roth) until no further increase of OD_540 nm_ was detected. Full-length ABCB10 was added to the destabilized lipids in a 1:1 (wt/wt) protein-to-lipid ratio and incubated at room temperature for 15 min with gentle agitation. 40 mg/mL BioBeads were added for 30 min at room temperature, another 40 mg/mL BioBeads for 60 min at 4 °C, another 40 mg/mL BioBeads over night at 4 °C and final 40 mg/mL BioBeads for 2 h at 4 °C. The BioBeads were removed over a glass filter and washed with buffer containing 20 mM Tris/HCl, 100 mM KCl, 10 mM MgCl_2_, pH 7.5 to a 1:10 dilution. Proteoliposomes were collected by centrifugation (267,000 g, 4 °C, 20 min, 70 Ti Optima L-90K Ultracentrifuge, Beckman Coulter), washed twice with the same buffer and finally resuspended to a lipid concentration of 10 mg/mL.

### 2.4. Purification of ABCB10-NBD

Cell pellets were resuspended in 50 mM Tris/HCl, 150 mM NaCl, 1 mM EDTA, pH 7.8 with DNAse and protease inhibitor (cOmplete EDTA-free, Roche). The cells were lyzed using a French press (SLM Aminco) and subsequently centrifuged (109,000 g, 4 °C, 45 min, JA-30.50, Beckman Coulter). The supernatant was applied to a Strep-Tactin column (Superflow resin, IBA Lifesciences) in an FPLC system (NGC Chromatography System, Bio-Rad). The applied sample was washed with 20 CV of washing buffer and the protein was eluted with 4 CV of the same buffer containing 2.5 mM desthiobiotin. For FTIR measurements, the buffer was exchanged to 50 mM NaCl, 50 mM Tris/HCl, 50 mM MgCl_2_, pH 7.8 using filter devices (Amicon, Ultra-15 and Vivaspin 500, Sartorius) with a 10 kDa cutoff and the protein was concentrated to 5.3 mM.

### 2.5. FTIR spectroscopy on ABCB10 and ABCB10-NBD

FTIR measurements on full-length ABCB10 were performed on a Bruker Vertex 80 spectrometer with a mercury cadmium telluride (MCT) detector equipped with a diamond ATR cell (DuraSample*IR* II, SensIR Technologies) with nine active reflections. Spectra were recorded with 2 cm^-1^ resolution and a mirror velocity of 160 kHz. Fourier transform was performed with a zero-filling factor of four. The wavelength dependence of the penetration depth in the ATR spectra was corrected by multiplying with the wavenumber and dividing by 1400 cm^-1^.

For the absorption spectrum of full-length ABCB10, 5 µL of proteoliposomes with purified ABCB10 reconstituted in *E. coli* lipids were placed on the ATR cell, concentrated for five minutes using a gentle stream of argon, rehydrated in 500 µL 10 mM KCl solution, and washed five times with KCl solution (5.7 mL, 1 mL/min) to remove residual buffer.

The absorption spectrum of ABCB10-NBD was recorded in transmission mode on a Bruker IFS 66v spectrometer with an MCT detector. A long wave pass filter (cut-off: 2036 cm^-1^, LP-4500, Spectrogon) was used to restrain the range of the measurements to below 2256 cm^-1^. Spectra were recorded with 2 cm^-1^ resolution and a mirror velocity of 150 kHz. Fourier transform was performed with a zero-filling factor of four. Experiments were performed at 10 °C. A droplet of 8 mM protein solution was applied to a BaF_2_ window and kept at atmospheric pressure for 5 min to gently reduce the water content before being sealed with a second window. For both spectra, water absorption was subtracted manually using a reference spectrum of water. Spectra were smoothed with a moving average of 25 points and the second derivative was calculated using Origin 2022.

### 2.6. Perfusion-induced ATR-FTIR difference Spectroscopy on ABCB10

For perfusion-induced ATR-FTIR difference spectroscopy, a home-built flow-cell setup was used. The ATR cell is equipped with a thermostatization element on which a stainless-steel attachment is placed to create a flow cell with only 500 µL volume. Two cannulas reach into the flow cell and enable an exchange of the buffer volume by a syringe pump (Nemesys S, Cetoni).

Two buffer solutions were prepared which only differ in the component of interest. Buffer A contained 100 mM Tris/HCl, 100 mM KCl, 10 mM MgCl_2_ and 18 mM NaCl and buffer B 4 mM Na_2_ATP (Grade I, ≤99%, Sigma Aldrich), 100 mM Tris/HCl, 100 mM KCl and 14 mM MgCl_2_. For full transport cycles, 50 µM biliverdin hydrochloride was added to buffer B. Both buffers were adjusted to the same pH value of 7.8, filtered and degassed. Sodium chloride was added to buffer A to account for changes in the ionic strength of the second buffer solution due to the addition of MgATP. The concentration of sodium chloride was optimized to minimize changes in layer thickness of an *E. coli* lipid bilayer in response to buffer exchange. Experiments were performed at 20 °C and all buffers were kept at 20 °C using a water bath.

For measurements on full-length ABCB10, 5 µL of membrane fractions were placed on the diamond ATR cell and concentrated for five minutes using a gentle stream of argon. Afterwards, the sample was rehydrated in 500 µL of buffer A using the flow cell and equilibrated overnight. Prior to the measurement, the sample was washed seven times with buffer A (5.7 mL, 1 mL/min) to fully exchange the buffer. For difference spectra, buffer A and B were pumped alternatingly with a continuous flow of 1 mL/min. A background (512 scans) was recorded after the first buffer was pumped and a sample measurement (512 scans) was recorded at the end of the flow of 4.75 mL of the second buffer. Difference spectra were generated by subtracting reference spectra of MgATP and MgATP/biliverdin, respectively, recorded by perfusion without protein from the spectra with protein. For futile cycles, six independent preparations were investigated with a total of 42,008 scans each for MgATP addition and removal and 40,448 scans for the reference spectra without protein. For full transport cycles, seven independent preparations were investigated with a total of 53,334 scans for MgATP/biliverdin addition, 51,712 scans for MgATP/biliverdin removal, and 51,200 scans for the reference spectra without protein.

### 2.7. Perfusion-induced ATR-FTIR difference Spectroscopy on liposomes from *E. coli* lipid extract

To determine the changes in layer thickness of pure lipids induced by perfusion, liposomes were prepared from *E.coli* lipid extract as for the reconstitution of ABCB10. The sample was prepared on the ATR crystal with the same procedure as the membrane fragments. Perfusion-induced FTIR difference spectra were recorded using buffer B containing MgATP and 7,168 scans were averaged.

### 2.8. FTIR difference spectrum of ATP hydrolysis in solution

To obtain an IR spectrum of ATP hydrolysis, IR absorption spectra of the involved species were recorded. 4 mM solutions of Na_2_ATP, Na_2_ADP (ultrapure, VWR) and K_2_HPO_4_, respectively, were prepared in 100 mM Tris/HCl, 100 mM KCl, 10 mM MgCl_2_ and adjusted to pH 7.8. Absorption spectra were recorded using the flow cell setup by exchanging the solutions against pure buffer. 27648 scans were averaged for the absorption spectrum of ATP, 44032 scans for the absorption spectrum of ADP, and 28160 scans for the absorption spectrum of HPO_4_^2−^. The difference spectrum was generated by adding up the absorption of ADP and phosphate and subtracting the ATP absorption.

### 2.9. Light-induced FTIR difference spectroscopy on ABCB10-NBD with caged ATP

Light-induced FTIR difference experiments on ABCB10-NBD were performed using the same settings as for the absorption spectrum. 4 mM ABCB10-NBD in 50 mM NaCl, 50 mM Tris/HCl, 50 mM MgCl_2_, pH 7.8 and 5 mM 1-(2-nitrophenyl)-ethyl (NPE)-caged ATP were premixed and a 1.5-2.1 μL droplet of the sample solution was applied to a BaF_2_ window (20 mm diameter) and sealed without any drying with a second window with grease around the edge. The sample was illuminated for photolysis for three minutes with an LED (406 nm, 156.4 mW/cm^2^, Luxeon). 24,576 scans on six independent samples were averaged. For a reference spectrum of caged-ATP photolysis, 20 mM NPE-caged ATP (ThermoFisher Scientific) was prepared in 50 mM Tris/HCl, 50 mM NaCl, 50 mM MgCl_2_, pH 7.8, and illuminated for three minutes with the LED. 77,824 scans on two different samples were averaged.

### 2.10. Structural modeling of human ABCB10-NBD dimers

To structurally support the IR-spectroscopic results, we generated structural models of the experimentally investigated human ABCB10-NBD dimer. We modeled two distinct functional states; the MgATP-bound state, and the subsequent hydrolysis intermediate state containing bound ADP and HPO_4_^2-^. We employed a hybrid computational workflow combining deep learning-based structure prediction, template-based homology modeling, and QM/MM optimization. This integrative modeling workflow was adapted from a protocol originally developed for characterizing the biliverdin-binding active site of bacteriophytochromes [36]. Detailed methodological procedures can be found in the supporting information.

## 3. Results

### 3.1. Setup for perfusion-induced ATR-FTIR difference spectroscopy

For this study on the mitochondrial membrane transporter ABCB10, a flow cell with only 500 µL volume was developed for an ATR cell to minimize the time required for buffer exchange to five minutes and to minimize substrate consumption by limiting the exchanged volume to only 5 mL per repetition (Fig. 2A). A syringe pump enabled a buffer exchange with a controlled, continuous flow and a thermostatization was implemented for temperature-dependent measurements. An equilibration with 4 mL of buffer between reference and sample measurements ensured that the system is in a steady state. This approach guaranteed a high reproducibility with little sample-to-sample variation and allowed us to record difference spectra with high sensitivity induced by addition and removal of MgATP and biliverdin in continuous cycles.

**Fig. 2.**
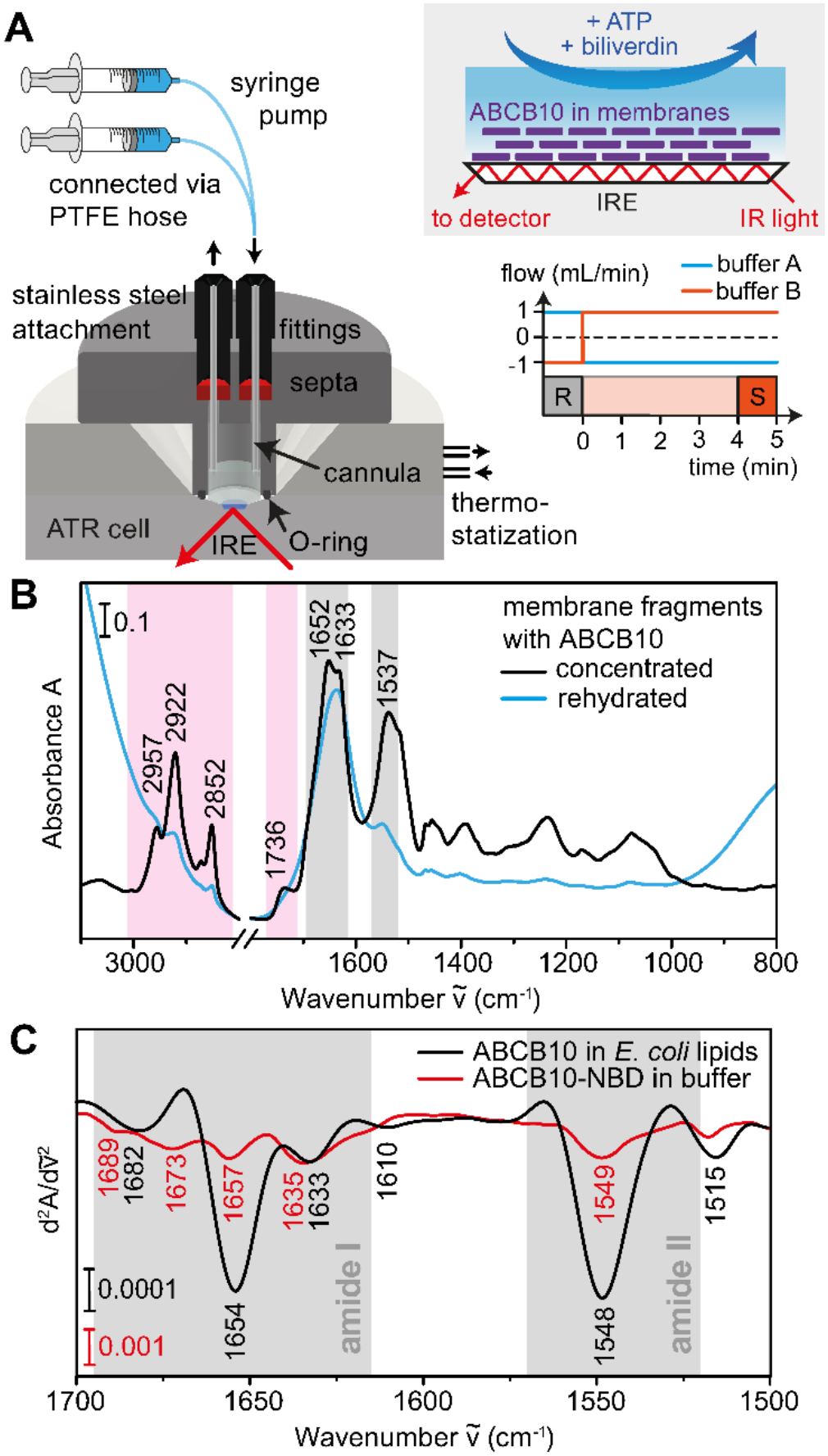
Setup for perfusion-induced ATR-FTIR difference spectroscopy and secondary structure analysis of ABCB10. (A) A hydrated film of proteins in membranes is prepared on the internal reflection element (IRE) of an ATR cell and the buffer above the film is exchanged to record perfusion-induced difference spectra by adding and removing substrates such as ATP. Here, a very small volume of the flow cell of 500 µL was achieved. IR difference spectra are recorded under perfusion after equilibration with 4 mL buffer between reference (R) and sample (S) measurements. (B) Absorption spectra during sample preparation show concentrated ABCB10 membranes and a rehydrated sample in buffer with dominant contributions from proteins (highlighted in grey) and lipids (highlighted in pink). (C) The secondary structure of purified ABCB10 reconstituted in *E. coli* lipids and of ABCB10-NBD in buffer was analyzed by calculating the second derivative of the absorption spectra in the amide I and amide II regions. ABCB10 is mainly (71 %) α-helical with a prominent signal at 1654 cm^-1^ and contains β-sheets according to signals at 1633 and 1682 cm^-1^. The respective signals of β-sheets in ABCB10-NBD are observed at 1635 and 1689 cm^-1^ and the α-helix signal is significantly decreased due to the lacking TMDs.

### 3.2. Preparation, ATPase activity and secondary structure analysis of ABCB10 and ABCB10-NBD

ABCB10 was overexpressed in *E. coli* and the cells were lyzed to produce membrane fragments according to a protocol by Saxberg *et al.* [34]. Overexpression of ABCB10 was checked using SDS-PAGE and the integrity of the full-length protein was confirmed by Western blot using antibodies against C-terminal and N-terminal tags (Fig. A.1). The ATPase activity of full-length ABCB10 in membrane fragments at 20 °C without substrate was determined as (14.7 ± 1.2) nmol phosphate (mg protein)^-1^ min^-1^ indicating the presence of a functional transporter.

Membrane fragments were concentrated on the diamond surface of the IRE in preparation for the measurements. The IR absorption spectrum of the concentrated sample serves as a quality control and shows typical absorption bands of lipid tails at 2957, 2922, and 2852 cm^-1^ and lipid head groups at 1736 cm^-1^ (pink in Fig. 2B) [37]. Moreover, dominant bands in the amide I region (1695 - 1615 cm^-1^) and amide II region (1570 - 1520 cm^-1^) from vibrations of the protein backbone are resolved [24] (grey in Fig. 2B), which highlights the high protein-to-lipid ratio. After rehydration with buffer for perfusion-induced difference spectroscopy, the spectrum shows mostly water absorbance at 1637 cm^-1^ (Fig. 2B). The high absorbance ratio of amide I/water (1637 cm^-1^) to amide II (1550 cm^-1^) confirms that the protein is well hydrated.

To analyze the secondary structure of full-length ABCB10, we made use of the fact that the amide I and - to a lesser extent - the amide II bands of a protein are sensitive to its secondary structure [24]. ABCB10 was purified and reconstituted into *E. coli* lipid extract. The IR absorption spectrum of the hydrated proteoliposomes was corrected for water absorption and the second derivative spectrum was calculated to separate overlapping bands in this spectral region (Fig. 2C). ABCB10 shows the presence of α-helices with a prominent signal at 1654 cm^-1^ and the presence of β-sheets at 1633 and 1682 cm^-1^. A high α-helix content of 71 ± 6 % was determined from the absorption spectrum using the procedure of Goormaghtigh *et al.* [38], which is in agreement with the crystal structure with 63 % content (PDB code: 3ZDQ). The 16 tyrosine residues of ABCB10 are reflected in the signals at 1610 and 1515 cm^-1^ [24].

To localize the contributions to the bands within ABCB10, we expressed and purified the isolated NBD (ABCB10-NBD) as a soluble protein. The ATPase activity at 20 °C was determined as (0.43 ± 0.08) nmol phosphate mg^-1^ min^-1^, which is significantly lower than that of the full-length protein. This low activity is a common observation for isolated NBDs, as dimerization is the prerequisite for ATP hydrolysis and isolated NBDs lack the preorientation of the full-length transporter [39]. Secondary structure analysis of ABCB10-NBD showed signals of α-helices at 1657 cm^-1^, of loop structures at 1673 cm^-1^, and of the β-sheet at 1635 and 1689 cm^-1^ (Fig. 2C). The assignment of the β-sheet vibrations is supported by a good agreement in frequency with quantum chemical calculations on apo-ABCB10-NBD (Fig. A.2).

In comparison, the IR absorption of full-length ABCB10 is dominated by the α-helix contribution, which mainly originates from the TMDs and is lost in the isolated NBDs. The only β-sheet of ABCB10 is located in the NBDs [14,15]. Accordingly, the main absorption at 1635 cm^-1^ of the NBD matches the one observed for the full-length transporter while the high-frequency component is shifted from 1682 to 1689 cm^-1^ in the isolated NBD.

### 3.3. Response of full-length ABCB10 to MgATP addition and signals from ATP hydrolysis

In the presence of MgATP and the absence of substrate, ABCB10 undergoes futile cycles in which ATP is hydrolyzed without transport of a substrate. To study these futile cycles with IR spectroscopy, MgATP was added by perfusion to the adsorbed membrane fragments at 20 °C. The difference spectrum for the addition of MgATP shows predominantly bands of MgATP in solution (Fig. A.3). To isolate the small difference signals of the responses of ABCB10 to MgATP addition, an absorption spectrum of MgATP in solution was scaled to the difference spectrum and subtracted (Fig. 3B). Next, the sample was perfused with buffer without MgATP. Multiple alternating rounds of MgATP addition and removal were performed per sample and signals of six independent preparations were averaged to increase the signal-to-noise ratio. The sample-to-sample variation shows the reproducibility of the observed difference signals (Fig. A.4).

**Fig. 3.**
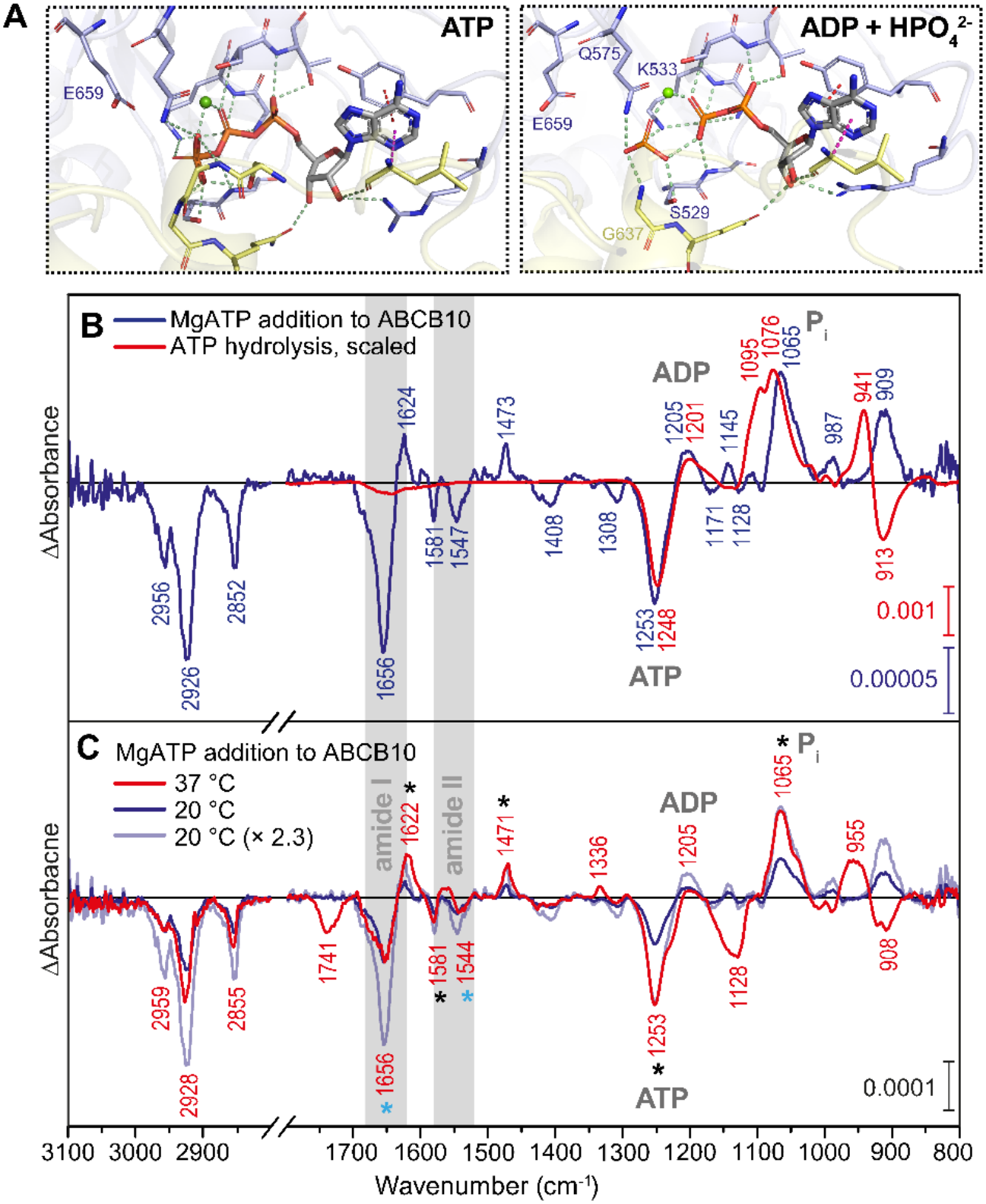
IR difference spectra of MgATP addition to full-length ABCB10. (A) Structural models of dimerized human ABCB10-NBDs obtained by QM/MM-optimized deep-learning structure prediction with bound MgATP (left) and Mg^2+^ + ADP + HPO_4_^2-^ (right). Amino acids coordinating the nucleotide and the catalytic E659 are shown as sticks and the respective contacts [42] are visualized as dashes. (B) IR difference spectra of ABCB10 induced by MgATP addition show difference signals in the amide I and II region, in the lipid region at above 2800 cm^-1^ and in the phosphate region below 1400 cm^-1^. Signals of ABCB10 in the phosphate region were assigned by comparison to a difference spectrum for hydrolysis of ATP in solution. ATP conversion takes place as identified by the band at 1253 (−) cm^-1^ originating from ATP and the bands at 1205 (+) and 1065 (+) cm^-1^ originating from ADP and phosphate. (C) Upon a change from 20 °C to 37 °C, the difference signals for ATP hydrolysis are increased, while two protein bands marked with a blue asterisk remain the same. After scaling the difference spectrum at 20 °C by a factor of 2.3 to the ATP hydrolysis signals at 37 °C, the difference bands marked with a black asterisk have the same intensity.

To assign the bands in the difference spectra, we systematically divided the accessible states of protein and nucleotides into two parts from fundamental kinetic considerations (Fig. A.5 and Table A.1). Accordingly, negative signals originate from apo-ABCB10 and MgATP in solution. Positive signals arise from the different states of the working ABCB10 transporter including the ATP- or ADP/phosphate-bound state, and from the bound nucleotides. Signals from ADP and phosphate in solution do not appear in the difference spectra because the hydrolysis products are washed away by continuous perfusion [21].

One advantage of IR spectroscopy is that all the components of the sample, i.e., protein, lipids and substrates, can be observed at the same time in one difference spectrum (Fig. 3). In the amide I and amide II region, difference signals reveal secondary structure changes of ABCB10 in response to MgATP. The band at 1656 (−) cm^-1^ points to a change in α-helices and the band at 1624 (+) cm^-1^ to a gain in β-sheet content. The difference bands at above 2900 cm^-1^ are dominated by the hydrocarbon tails of lipids. Simultaneously, ATP hydrolysis can be observed in the region below 1300 cm^-1^ mainly caused by the phosphate absorption of nucleotides, which change by ATP hydrolysis. Assignments of IR difference bands are summarized in Table A.2.

First, we analyzed the spectral region below 1300 cm^-1^. For comparison, an IR difference spectrum of ATP hydrolysis in solution was generated by recording and adequately combining the absorption spectra of the individual species (Fig. A.6). In the comparison of the MgATP addition to ABCB10 with the ATP hydrolysis in solution (Fig. 3B), the loss of MgATP in solution is observed via the asymmetric stretching vibration ν_as_(α-/β-PO_2_^−^) at 1253 (−) cm^-1^ [40]. Newly formed protein-bound ADP leads to a difference band of ν_as_(α-PO_2_^−^) at 1205 (+) cm^-1^ [27] with matching intensity to the conversion in solution. Protein-bound hydrogen phosphate is observed at the prominent difference bands at 1065 (+) and 987 (+) cm^-1^, assigned to ν_as_(PO_3_^2−^) and ν_s_(PO_3_^2−^), respectively. Of note, the band at 1065 (+) cm^-1^ is shifted to lower wavenumbers by 11 cm^-1^ compared to the band in solution [41], which provides evidence for the binding of phosphate to the protein. The difference bands of ν(P-O) of ATP and ADP in the spectral region below 950 cm^-1^ are shifted between solution and protein because the generated ADP remains bound to the protein. The generation of protein-bound ADP and phosphate confirms that ATP hydrolysis by ABCB10 takes place in the sample under the conditions of our experiments.

To gain insight into the coordination mode of the protein-bound hydrolysis products, quantum mechanics/molecular mechanics (QM/MM)-optimized deep-learning structure predictions were performed on the dimerized ABCB10-NBD with bound MgATP as well as with bound Mg^2+^, ADP and HPO_4_^2-^ (Fig. 3A). This method was employed, because no experimental structure of dimerized ABCB10-NBDs with bound ATP or ADP has been solved and the AlphaFold3-predicted structure with MgATP showed insufficient contacts of amino acids with the bound nucleotide (Fig. A.7). In principle, phosphate can be bound in both protonation states, HPO_4_^2-^ and H_2_PO_4_^-^, but it is assumed that HPO_4_^2-^ is detected in these measurements due to the deviating IR absorption of H_2_PO_4_^-^ (Fig. A.6C). The predicted structure of bound HPO_4_^2-^ shows a strong coordination by the surrounding amino acids like Q575, K533, S529 and G637 from the other monomer, as well as a coordination of Mg^2+^. The structure highlights the strong association of cleaved HPO_4_^2-^ with the protein binding pocket and gives a possible explanation for the observed frequency downshift by 11 cm^-1^ compared to HPO_4_^2-^ in solution.

Next, we investigated MgATP addition to ABCB10 at the physiological temperature of 37 °C to test whether this increase leads to any changes in signal (Fig. 3C). The difference spectrum shows clear signals for ATP hydrolysis including the ν(P-O) difference bands at 941 (+) cm^-1^ and 913 (−) cm^-1^. The difference band of ν_as_(γ-PO_3_^2−^) of ATP in solution at 1129 (−) cm^-1^ becomes visible compared to the measurement at 20 °C. The difference signals for ATP depletion and phosphate generation are increased by a factor 2.3 by the rise in temperature. Although the experiments are not time-resolved, the steady-state composition of the sample is directly influenced by the kinetics of the reaction as the intermediate with the slowest decay kinetics accumulates. Thus, this increase shows that a higher fraction of ABCB10 is in the product bound state at 37 °C pointing to a higher hydrolysis rate, in agreement with previous reports on a higher ATPase activity of ABCB10 at 37 °C [16]. In contrast, protein signals at 1656 (−) and 1547 (−) cm^-1^ have the same intensity at both temperatures (blue asterisk in Fig. 3C). Interestingly, the difference bands at 1624 (+), 1581 (−) and 1473 (+) cm^-1^ scale with the difference bands for ATP hydrolysis (black asterisk in Fig. 3C). Thus, these bands result from a process directly connected to ATP hydrolysis, most likely the NBD dimerization. Indeed, an increase in temperature to 37 °C has been demonstrated to lead to a more effective dimerization of the NBDs in the full-length transporter [17]. Therefore, the signals at 1624 (+), 1581 (−), and 1473 (+) cm^-1^ are tightly linked to ATP hydrolysis.

### 3.4. Response of ABCB10-NBD to uncaging of ATP

To localize the changes in secondary structure observed for the full-length transporter, ABCB10-NBD was investigated by IR difference spectroscopy. Soluble proteins cannot be investigated using perfusion-induced ATR-FTIR difference spectroscopy because they do not adhere to the surface of the IRE. This is why NPE-caged ATP in the presence of Mg^2+^ was used to photolytically release MgATP bound to ABCB10-NBD, as performed for the MsbA-NBD [27]. The IR difference spectrum mainly shows the typical bands for the photolysis of NPE-caged ATP (Fig. 4A). The νas(NO2) and νs(NO2) vibrations of caged ATP at 1525 (−) cm^-1^ and 1347 (−) cm^-1^ show the depletion of the NPE-cage, while the ν(C=O) vibration at 1687 (+) cm^-1^ indicates the formation of the nitrosoacetophenone photoproduct [43]. Moreover, the ν_as_(PO_3_^2−^) and ν_s_(PO_2_^−^) vibrations at 1124 (+) cm^-1^ and 1093 (+) cm^-1^, respectively, show that MgATP is released after illumination [40]. A photolysis spectrum of NPE-caged MgATP in solution was recorded and scaled to the IR difference spectrum with ABCB10-NBD using the νas(NO2) and νs(NO2) vibrations. Thereby, contributions from the protein response were isolated in the spectral range 1687 – 1526 cm^-1^, which is free of signals from the photolysis of caged ATP (Fig. 4A).

**Fig. 4.**
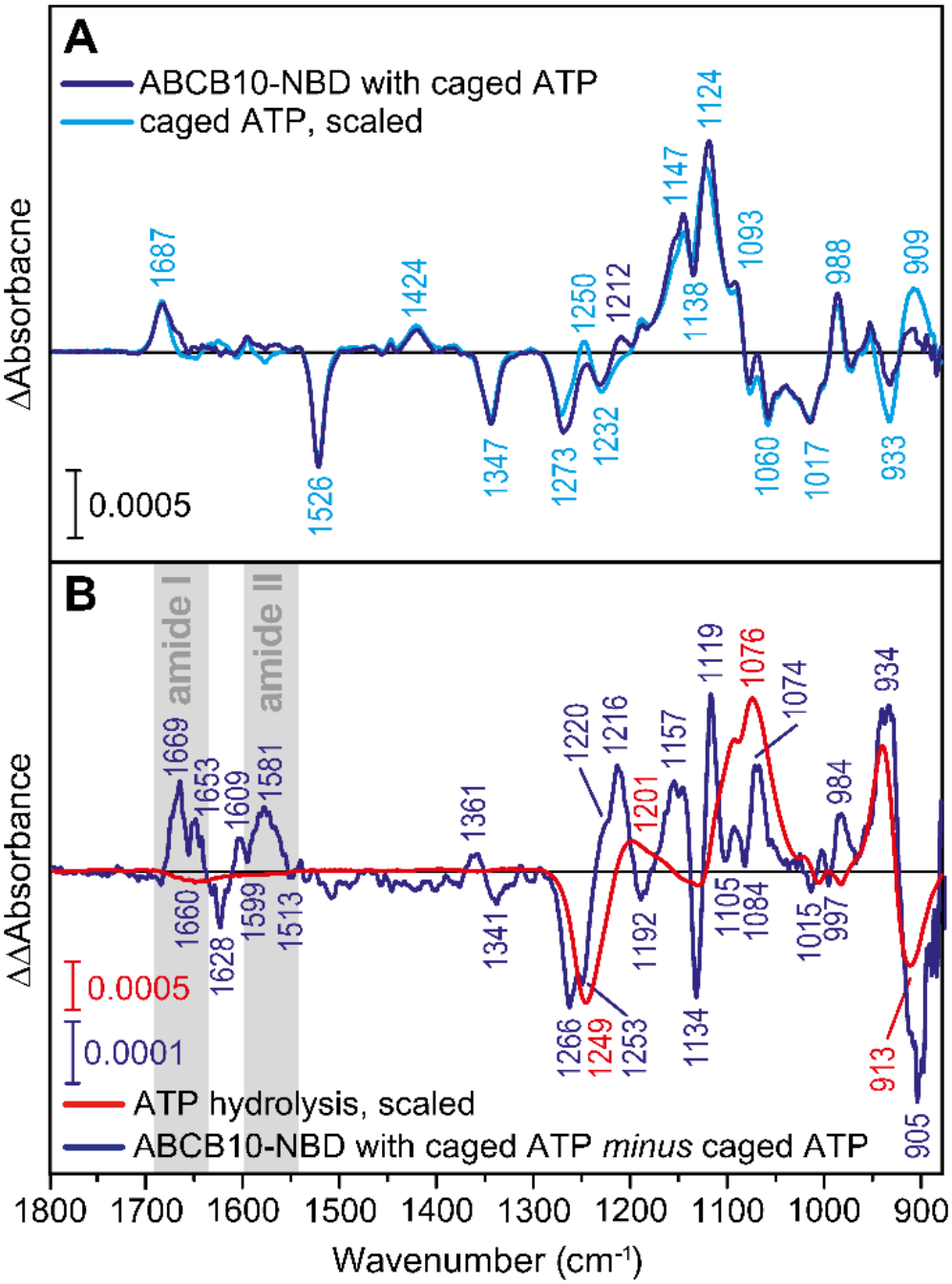
Light-induced IR difference spectra of ABCB10-NBD with caged ATP. (A) Photolysis of caged MgATP with 406 nm LED light was performed to generate a light-induced IR difference spectrum of ABCB10-NBD in comparison to that of photolysis of caged MgATP in solution. (B) The double difference spectrum of the two photolysis spectra reveals signals in the amide and phosphate regions. Comparison to the difference spectrum of MgATP hydrolysis in solution confirms that ATP is converted by the NBD after uncaging. Difference bands in the amide I and II region point to changes in secondary structure of the NBD accompanying ATP hydrolysis.

The resulting double difference spectrum reveals a complex signal pattern resulting from the different bound and unbound states of reactants and products (Fig. A.5C and Table A.1). In the analysis we focus first on the signals originating from enzymatic activity of ABCB10-NBD (Fig. 4B). The comparison to the IR difference spectrum of ATP hydrolysis in solution clearly shows that ATP is hydrolyzed by ABCB10-NBD indicated by negative signals from the loss of free ATP and positive signals from the generation of ADP and phosphate. Detailed assignments of the difference bands are summarized in Table A.3. The ν_as_(β-PO_3_^2−^) at 1119 (+) cm^-1^ vibration of ADP is not shifted as for MsbA-NBD [27], however, the band is significantly narrower than for free ADP. The ν_as_(α-PO_2_^−^) vibration, visible as the shoulder at 1220 (+) cm^-1^, is blue-shifted by approx. 10 cm^-1^, which may indicate the detection of protein-bound ADP. The generation of phosphate is reflected by the ν_as_(PO_3_^2−^) vibration at 1074 (+) cm^-1^. Comparison to the observations reported for MsbA-NBD shows that phosphate is released [27].

Moreover, a group of difference signals was detected in the amide I and II region representing secondary structure changes in ABCB10-NBD that accompany ATP hydrolysis (Fig. 4B) [27]. The signal at 1628 (−) cm^-1^ points to a loss in β-sheet content. The signal at 1653 (+) cm^-1^ is tentatively assigned to gain in α-helical content and the bands at 1669 (+) / 1660 (−) cm^-1^ to a change in loop structure.

The changes in the amide I and amide II region of ABCB10-NBD are compared to those in full-length ABCB10 (Fig. 5A). The caged-MgATP-bound state of the dimerized NBDs leads to negative signals in the photolysis spectrum, while the same MgATP-bound state of full-length ABCB10 leads to positive signals in perfusion-induced IR difference spectroscopy (Fig. A.5C and Table A.1). Therefore, the spectrum of ABCB10-NBD is inverted for better comparability. In both spectra, β-sheet signals appear at 1624 / 1628 (+) cm^-1^ which are associated with an ATP-bound state with dimerized NBDs and were used to scale the spectra. Accordingly, dimerization upon ATP binding leads to a gain in β-sheet content in the NBDs. The similarity is underscored by the negative signal at 1581 cm^-1^, which appears in both spectra with similar intensity. The only β-sheet of ABCB10 is located in the NBD in direct proximity to the ATP binding site in the QM/MM model (Fig. 5B) which supports a sensitivity of the β-sheet signal to ATP binding and dimerization of the NBDs.

**Fig. 5.**
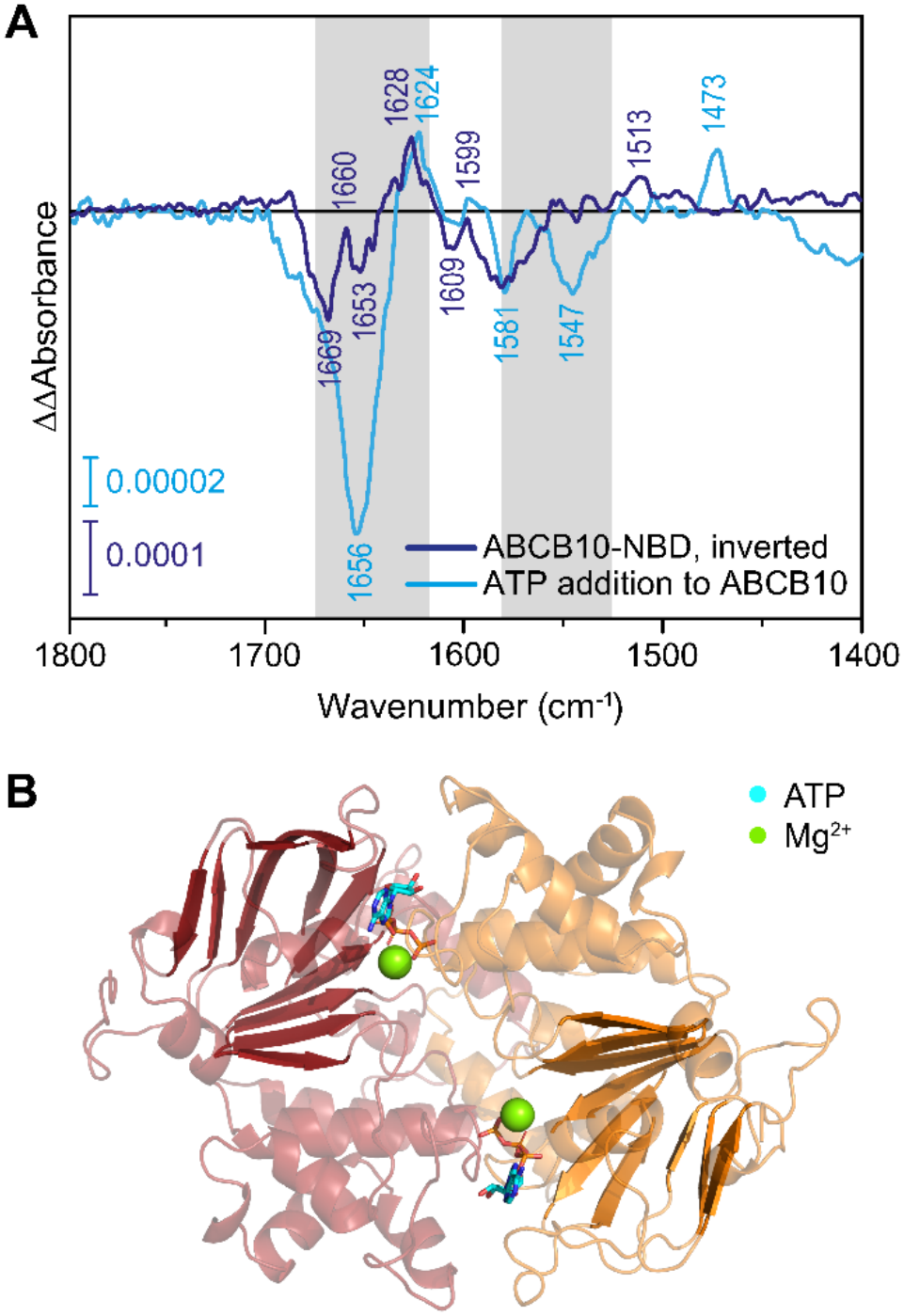
Comparison of the responses of ABCB10 and ABCB10-NBD to addition of MgATP. (A) Changes in secondary structure of ABCB10-NBD from photolysis of caged ATP are compared to those of the full-length transporter from perfusion with MgATP. The difference spectrum of ABCB10-NBD was inverted to account for the different signs of the contributing species. The presence of a β-sheet signal at 1624 / 1628 (+) cm^-1^ in both spectra reveals that the β-sheet responds to NBD dimerization. (B) The QM/MM-optimized deep-learning structure prediction of the NBD dimer with bound MgATP shows that the β-sheets are located in direct proximity to the ATP binding site, which supports their sensitivity to ATP binding.

### 3.5. Full-length ABCB10 under transport conditions

The binding of the substrate biliverdin to ABCB10 can be investigated by adding biliverdin but no ATP to the membrane fragments, so that biliverdin cannot be transported (Fig. 6A). The difference spectra show substrate accumulation as indicated by the characteristic absorption of biliverdin at 1695 (+), 1583 (+) and 1403 (+) cm^-1^ (black asterisk in Fig. 6A). Compared to free biliverdin, the amide and ν_as_(COO^−^) vibrations are blue-shifted (Fig. A.8), further supporting a binding to the protein. Broad negative bands at 1642 (−) and 1542 (−) cm^-1^ do not originate from free biliverdin. Thus, these two signals point to changes in secondary structure of the protein and serve as markers for a conformational change of ABCB10 induced by binding of substrate.

**Fig. 6.**
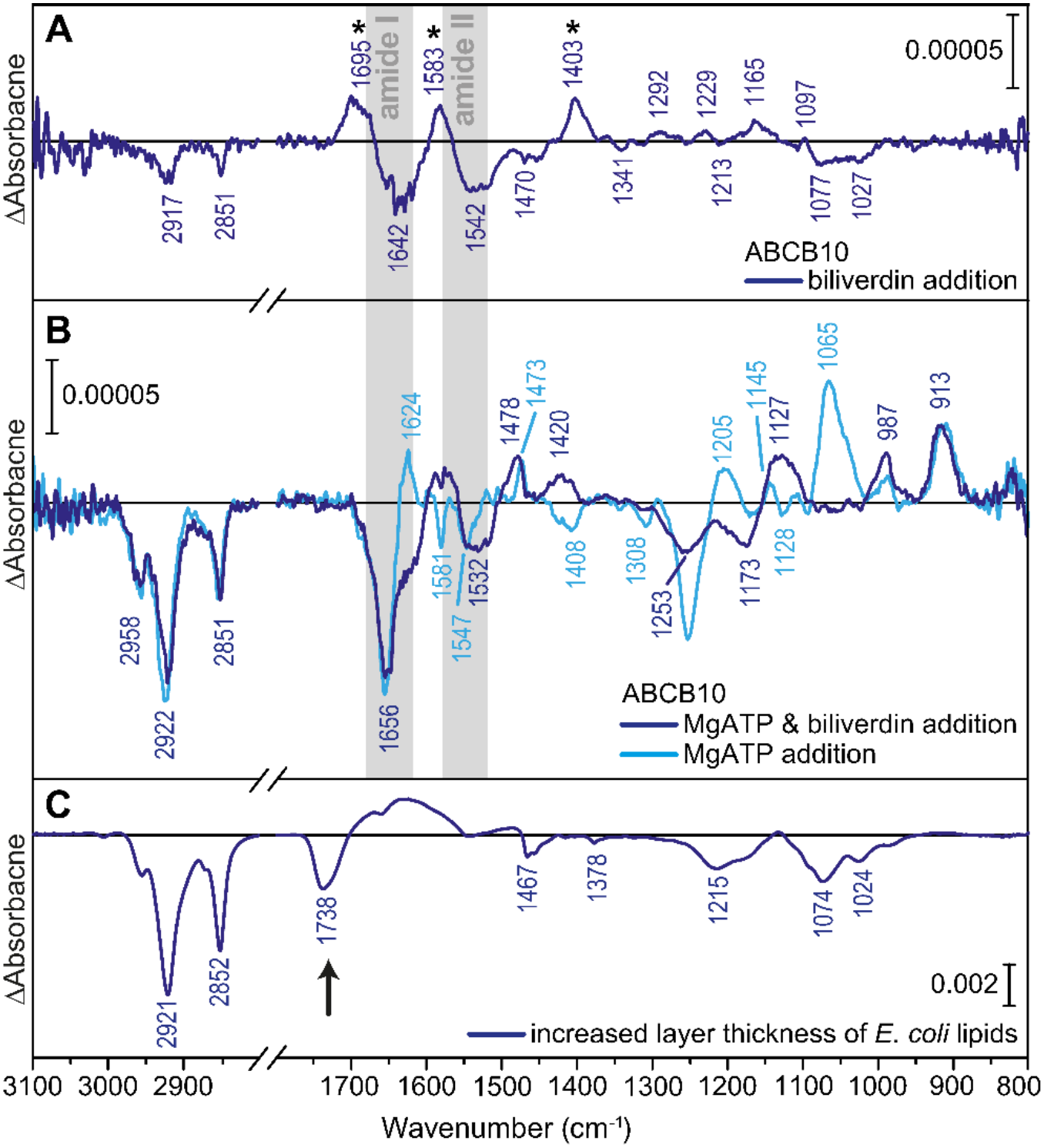
IR difference spectra of biliverdin binding to ABCB10 and of transport cycles by addition of biliverdin and MgATP. (A) The difference spectrum of addition of biliverdin to ABCB10 in the absence of MgATP shows signals from substrate binding because biliverdin cannot be transported. Positive signals marked with a black asterisk show an accumulation of biliverdin. The broad negative signals at 1642 (−) and 1542 (−) cm^-1^ indicate a response of the protein to binding of biliverdin. (B) The IR difference spectrum upon addition of biliverdin/MgATP to ABCB10 reveals the changes by the transport conditions. The comparison of the difference spectrum of the transport cycles with that of futile cycles without any scaling shows differences in response in secondary structure, especially a loss of the β-sheet signal at 1624 (+) cm^-1^ and alterations in the phosphate region. The presence of negative signals for ABCB10 response to biliverdin binding, but the absence of positive signals for biliverdin accumulation indicate that ABCB10 transports biliverdin. (C) A control experiment on lipids demonstrates that MgATP addition leads to an increase in layer thickness, which is detected as negative signals. The characteristic band of the lipid head group at 1738 cm^-1^ (indicated by an arrow) is missing in the difference spectra of futile and transport cycles, which accordingly do not show any change in layer thickness.

The transport cycle of full-length ABCB10 was accessed by adding both, MgATP and the native substrate biliverdin (Fig. 6B), which was compensated for in the analysis by subtracting the spectra of MgATP and biliverdin in solution. A concentration of 50 µM biliverdin was used, which is well above the concentration of 2.5 µM required for maximal activation [4]. The reproducibility of the experiment is highlighted by the low sample-to-sample variation (Fig. A.4). In the difference spectrum under transport conditions, the two negative marker bands of ABCB10 response to biliverdin binding are found, but the positive signals for biliverdin accumulation are missing, which indicates that ABCB10 transports biliverdin. The transport has not been directly captured in our perfusion-induced measurements, likely because the release after transport occurred too rapidly and free biliverdin was washed away. Other negative difference signals are assigned to arise from apo-ABCB10 and free MgATP. Positive signals originate from ABCB10 after hydrolysis with and without ADP/phosphate bound (Fig. A.5 and Table A.1).

A comparison to the futile cycles of ABCB10 shows significant changes in the protein response also pointing to an active transport (Fig. 6B). Of note, the difference spectra were not scaled so they reflect the actual signal intensities. The intensity of the prominent α-helix band at 1655 (−) cm^-1^ remains the same. At the same time, the β-sheet band at 1624 (+) cm^-1^ as marker for the futile cycles is lost and the negative contribution of the broad marker band induced by biliverdin binding to ABCB10 appears instead (Fig. 6A). The response in the phosphate region is altered under transport conditions as well. The difference band of MgATP at 1253 (−) cm^-1^ from ν_as_(α-PO_2_^−^/β-PO_2_^−^) is decreased in intensity while ν_as_(PO_3_^2−^) of protein-bound phosphate at 1065 (+) cm^-1^ is missing completely. These changes highlight that the product release in the transport cycle is significantly faster than in the futile cycle because less product-bound intermediate accumulates in the steady-state. Thus, we conclude that less dimerized species with bound hydrolysis products can be detected, because the products are directly released and washed away.

As a control experiment, membrane fragments without ABCB10 were produced and investigated by perfusion-induced difference spectroscopy under the identical conditions as for futile cycles and transport cycles of ABCB10 (Fig. A.9). The difference spectra show spectral signatures of ATP hydrolysis as well as protein and lipid difference bands, which reflect the presence of other ATPases in the natural bacterial membrane in the absence of ABCB10 overexpression. However, the band pattern in the protein and phosphate regions clearly differs in the presence and absence of ABCB10. Moreover, the strong effect of biliverdin addition is not observed anymore. Instead, biliverdin accumulates in the control experiment highlighting that it is only transported in the presence of ABCB10. Finally, the spectral range of 800-1050 cm^-1^ shows signals in the comparison that differ strongly and have opposite signs. In conclusion, the contributions of natural bacterial ATPases to the spectra of ABCB10 responses are small.

### 3.6. Responses of membrane lipids to transport cycles of ABCB10

It is noteworthy that negative signals in the lipid region are observed in the difference spectra for futile and transport cycles of ABCB10, which are at the same frequencies and intensities for both conditions (Fig. 6B). These signals originate from νas(CH3), νas(CH2) and νs(CH2) of the lipid tails [37]. To further investigate their origin, a control experiment was performed on *E. coli* lipid liposomes with MgATP addition in the absence of protein (Fig. 6C). A negative contribution of all absorption bands of the lipids and a positive water band was observed, which is the consequence of a reduced number of lipids within the constant penetration depth of the IR light into the sample. Accordingly, the experiment exemplarily shows the consequences of an increase in layer thickness by adding MgATP. In the difference spectra with ABCB10, however, only the signals of the lipid tails are visible (Fig. 6B). In particular, the prominent ν(C=O) vibration of the lipid head group at around 1740 cm^-1^ is missing (arrow in Fig. 6C), which confirms that the observed changes do not result from a change in layer thickness of the membrane fragments. Moreover, this comparison points to specific changes in the lipid tails which, however, do not appear in the lipid head groups. Additionally, the bandwidth of the difference bands is smaller in the ABCB10 difference spectra with (23.6 ± 0.5) cm^-1^ for νas(CH2) and (12.3 ± 0.5) cm^-1^ for νs(CH2) compared to (28.1 ± 0.3) cm^-1^ and (14.8 ± 0.3) cm^-1^ for the changes in layer thickness, which supports our claim of a specific response of the lipid tails caused by the ABCB10 movement.

## 4. Discussion

### 4.1. Changes in secondary structure of ABCB10 in futile and transport cycles

We summarized all our results and interpretations regarding structural changes of ABCB10 in the context of other findings in Fig. 7. A gain in β-sheet signal at 1624 cm^-1^ is observed upon MgATP binding and NBD dimerization of ABCB10. This signal is increased at 37 °C as compared to 20 °C (Fig. 3C), but lost in the presence of biliverdin (Fig. 6B). The signal originates at the NBD of ABCB10 because a similar signal was observed for the isolated NBD (Fig. 5A). NBD dimerization in ABCB10 has been demonstrated by luminescence resonance energy transfer [17], but there is, to our knowledge, no structure available of the dimerized state to aid in the interpretation. Crystal structures of ABCB10 with bound non-hydrolyzable ATP analogs resolved an inward-facing conformation with separated NBDs [15]. Secondary structure analysis of cryo-EM structures of the related apo-ABCB1 (PDB code: 7A65 [44]) and ABCB1 with bound MgATP in the outward-facing conformation (PDB code: 6C0V [45]) using the DSSP algorithm [46] suggests a pronounced increase in the β-sheet content of the NBDs from 81 to 101 amino acids upon dimerization. The strands of the β-sheet become elongated, which leads to an increase in the IR absorption due to the increased number of amide-CO oscillators in resonance; however, this should not affect the absorption frequency [24]. Thus, we propose an analogous elongation of the β-sheet by dimerization of the NBDs of ABCB10 upon MgATP and MgATP/biliverdin addition (Fig. 7). A signal detected at 1622 (+) cm^-1^ upon ATP addition to full-length MsbA matches the β-sheet signal observed for ABCB10 [28]. The quantitative separation of the contributions to the β-sheet signal by MgATP binding and by accompanying NBD dimerization might be obtained by future quantum chemical calculations.

**Fig. 7.**
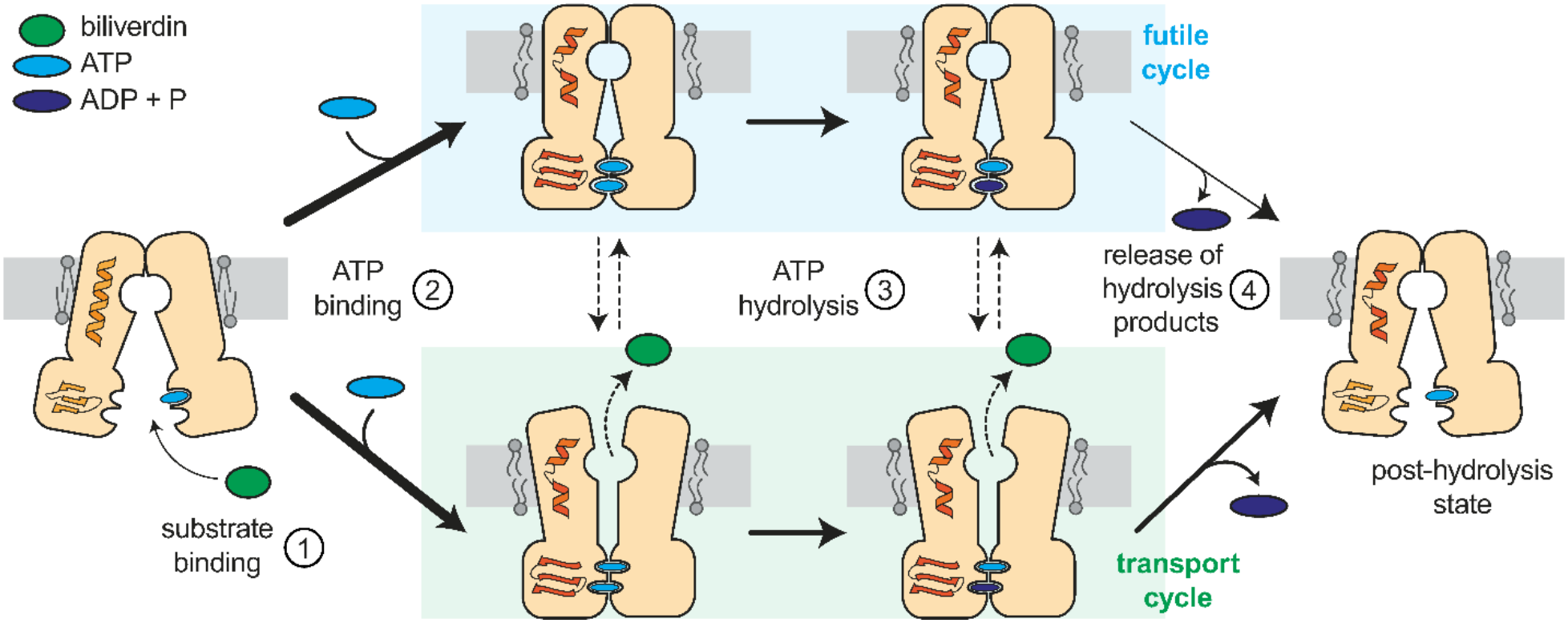
Proposed changes in structure during the futile and transport cycles of ABCB10. ABCB10 undergoes changes in secondary structure accompanied by a response of the surrounding lipids. The thickness of the arrows indicates the relative rate of the process. **(1)** In the transport cycle, the substrate biliverdin is observed to bind from the mitochondrial matrix causing unspecific changes in secondary structure of the transporter. **(2)** ATP binding to the NBDs leads to the dimerization of the NBDs and an elongation of β-sheets detected by FTIR spectroscopy. **(3)** ATP hydrolysis is slower than ATP binding [27]. In the active state, kinking of α-helices takes place and the lipids surrounding ABCB10 become more disordered according to FTIR spectroscopy. We have not resolved the timing of substrate release and cannot distinguish between an occluded and an outward-facing conformation. **(4)** Release of the hydrolysis products triggers the transition to a post-hydrolysis state with monomeric NBDs. This step is slow because the product-bound state accumulates in our steady-state experiments, and is accelerated by the presence of substrate. The β-sheets return to the initial state whereas the α-helix kinking and lipid changes remain independent from NBD monomerization.

A prominent loss in α-helical signal of ABCB10 was observed upon MgATP addition (Fig. 3B), which is not affected by either an increase in temperature to 37 °C or by the addition of biliverdin. The change in α-helices is located in the TMDs because it was not observed for the isolated NBDs (Fig. 5A). For ABCB1, a kinking and partial unfolding of α-helices was resolved in the TMDs upon the transition from the inward- to the outward-facing conformation. MD simulations predicted a kinking of helices TM4 and TM10, which influences the lipid accessibility of the substrate binding pocket [47]. Cryo-EM structures of ABCB1 show a kink and partial unfolding in TM1 directly connected to substrate transport [48]. In IR difference spectra, such a kinking would lead to a loss of coupling of amide-CO oscillators [24] and thus might lead to the observed negative signal. The accompanying smaller positive signal at higher wavenumber from the shorter helices was not resolved here possibly due to the low extinction coefficient. We accordingly suggest that we may have observed an analogous kinking and partial unfolding of TMD α-helices in the activated ABCB10 transporter (Fig. 7). In pioneering FTIR studies on MsbA, changes in secondary structure of the full-length protein were demonstrated to match those of the isolated NBDs [27,28]. Signals from the TMDs might have been attenuated because of the different approach of uncaging, by the missing lipid context of the detergent-solubilized preparation, or by specific differences in mechanism between ABCB10 and MsbA. It has already been shown that the function of ABC transporters is highly dependent on their context [16]. In this study, the use of a natural membrane and the observation under transport conditions at 37 °C may have enabled us to gain insights into the active states of the transporter.

### 4.2. Product release as a limiting step in the ABCB10 cycle

We propose that product release is slow in the ABCB10 cycle, as we detected an accumulation of bound ADP and phosphate in the futile cycles of ABCB10 in the steady state (Fig. 3B). Reaction kinetics are reflected in the steady-state composition of the sample because the intermediate with the slowest decay kinetics accumulates. ATP hydrolysis fast in our experiments, because no bound ATP was observed. The reaction kinetics then change between futile and full transport cycles, because only bound ADP, but not phosphate, was detected for the full transport cycles. We conclude that the presence of the allocrite accelerates the cycle by promoting the release of the hydrolysis products (Fig. 7). Accordingly, we infer that a mixture of the product-bound outward-facing state and the post-hydrolysis state was observed in the transport cycles, while the outward-facing conformation accumulated in the futile cycles. In the time-resolved FTIR study on MsbA, it has been clearly demonstrated that ATP binding is faster than ATP hydrolysis, which accordingly has been suggested to constitute the rate-limiting step [27]. In the final time steps of these experiments, ADP was still bound to the protein. Accordingly, the release of ADP may be even slower than ATP hydrolysis.

Cryo-EM experiments on other ABC transporters under turnover conditions show an accumulation of structures with bound hydrolysis products. The release of ADP and phosphate is required for a separation of the NBDs and was identified as the rate-limiting step in the bacterial transporter TmrAB [49]. For ABCC1, the dissociation of the NBD dimer is the rate-limiting step and ATP hydrolysis is accelerated in the presence of substrate by facilitating the transition from inward-facing to outward-facing conformation [50]. This conclusion is confirmed by findings for ABCG2, which show that the transition between an inward-open and an occluded conformation is controlled by the substrate [51]. As the release of the cleaved phosphate similarly is a key step in completing the ABCB10 cycle, the detection of bound phosphate is of particular interest. The predicted structure of the ADP- and HPO_4_^2-^-bound NBD dimer indicates a strong coordination of HPO_4_^2-^ by the surrounding amino acids (Fig. 3A). The vibrational frequency of bound phosphate is red-shifted compared to solution (Fig. 3B), as opposed to the blue-shift of bound phosphate observed for GTPases [52]. This comparison highlights the differences in the ATP binding pocket and the mechanism between NBDs and GTPases, especially a likely difference in the protonation state of the bound phosphate intermediate. We cannot exclude that the low frequency of phosphate in ABCB10 may be caused by the unusual geometry of the catalytic glutamate E659 in ABCB10, which is tilted away from the ATP binding pocket in the crystal structure as compared to other ABC transporters [15].

Of note, it has been reported that ABC transporters can show adenylate kinase activity converting ADP to AMP and ATP [53]. In our experiments, a adenylate kinase activity was not detected for ABCB10, as no positive bands of AMP are visible in the difference spectra (Fig. A.10). This may be a direct consequence of the high availability of ATP in the perfusion experiments, which competitively prevents ADP from binding for a sufficiently long period of time to act as a substrate.

### 4.3. Disordering of bound lipids by ABCB10 activity?

ABCB10 activity may cause a disordering of bound lipids because we observed a lipid response to the structural changes of the transporter during both, the futile and transport cycles of ABCB10 (Fig. 6B). The negative, narrow difference signals originate from the lipid tails and are not caused by a simple change in concentration of lipids within the probed volume. Previous IR studies have shown a decrease and broadening of the CH2/CD2 signals during the phase transition from the gel phase to the fluid phase [54,55]. Such a change in the shape of the bands would be in agreement with the difference signals observed in this study. For ABCB10, we suggest that a reduction in the interaction of lipids to the working transporter may cause a change in lipid order that resembles a localized phase transition from an ordered to a disordered phase (Fig. 7). Indeed, a specific and high affinity binding of cardiolipin to ABCB10 has been demonstrated [18]. In the crystal structures of ABCB10 [15], the electron density for cardiolipins has been resolved with a shorter fatty acid chain when nucleotide was bound, which may point to a more flexible tail in the active transporter. Alternatively, the known lipid flippase activity of ABC transporters may produce a difference signal of lipids [56], but is considered to be unlikely, because active transport of lipids by ABCB10 has not been reported and flippase activity should differ between futile and transport cycles, which was not observed. We cannot discriminate from the spectra which type of lipid causes the signals. Phosphatidyl choline, phosphatidyl ethanolamine and cardiolipin are the most abundant phospholipids in mitochondria, whereas the membrane of *E. coli* cells present in our study was mostly composed of phosphatidyl ethanolamine with a significant fraction of cardiolipin highlighting the bacterial origin of mitochondria [33]. Of note, a change in lipid composition, in particular of cardiolipin and cholesterol, may also affect the activity of the transporter [14,18], which would be reflected in lower difference signals in the spectra when normalized to protein content. Accordingly, further studies are required on reconstituted ABCB10 with a systematic variation of lipid content.

### 4.4. Conclusions

Significant changes in secondary structure have been demonstrated here, to our knowledge, for the first time for the mitochondrial ABCB10 transporter. The outward-facing conformation has not been characterized by cryo-EM or X-ray crystallography. Specific changes in β-sheets of NBDs and α-helices of TMDs accompany ATP binding with NBD dimerization. We observed ATP hydrolysis and biliverdin binding in transport cycles and demonstrate that product release is slow in the futile cycle and accelerated in the presence of the substrate. Moreover, we see strong binding of the cleaved phosphate possibly due to an unusual binding geometry reflected in a frequency shift. Lipid tails respond to ABCB10 activation in futile cycles and transport cycles by a change in signals suggested to originate from an increase in lipid dynamics. These observations need to be further supported and analyzed by systematically changing lipid composition for reconstituted ABCB10 and by performing similar experiments on other ABC transporters.

To further advance the analysis and interpretation of ABCB10 kinetics, experiments with time-resolved IR spectroscopy such as rapid-scan FTIR would be of high interest. Alternatively, a further lowering of the buffer volume above the membrane protein stacks on the IRE might accelerate the buffer exchange for perfusion-induced spectroscopy towards the millisecond time regime. Complementary information from time-resolved cryo-EM experiments would be desirable to localize the observed changes in secondary structure more precisely.

## CRediT authorship contribution statement

**Corinna Strothenke**: Conceptualization, Methodology, Validation, Formal analysis, Investigation, Writing – original draft, Writing – review & editing, Visualization. **Henry Bockhorn:** Validation, Formal analysis, Investigation, Writing– review & editing. **Ricarda Künne**: Formal analysis, Writing – review & editing, Visualization. **Till Rudack**: Software, Resources, Writing – review & editing, Supervision. **Tilman Kottke**: Conceptualization, Resources, Writing – original draft, Writing – review & editing, Supervision, Project administration.

## Acknowledgements

We thank Ina Ehring and Daniel Schröder for excellent technical assistance.

## Appendix A. Supplementary data

Supplementary data to this article can be found online.

## Data availability

Data will be made available on request.

