## Supplementary Material for "Structural changes in the human mitochondrial transporter ABCB10 under turnover and transport conditions revealed by infrared difference spectroscopy"

*For correspondence: Tilman Kottke, tilman.kottke@uni-bielefeld.de


### Material included:



| | |
|---|---|
| Figure A.1 | SDS-PAGE and Western blot analysis of ABCB10 membrane fragments. |
| Figure A.2 | IR absorption of the ABCB10 β-sheet by quantum chemical calculations. |
| Figure A.3 | Procedure to generate the IR difference spectrum for ATP addition to full-length ABCB10. |
| Figure A.4 | Sample-to-sample variation for the perfusion-induced addition of ATP and ATP/biliverdin to ABCB10. |
| Figure A.5 | Schemes highlighting the different species contributing to the IR difference spectra. |
| Table A.1 | Species contributing as positive and negative signals to the IR difference spectra. |
| Figure A.6 | IR difference spectra of ATP hydrolysis in solution generated from an appropriate combination of experimental absorption spectra of the isolated compounds. |
| Figure A.7 | Comparison of ATP binding in a modeled ABCB10-NBD dimer structure, in an AlphaFold3-based ABCB10 structure, and in the cryo-EM structure of the homologous ABCB1. |
| Figure A.8 | IR absorption spectrum of biliverdin with assignments from quantum chemical calculations. |
| Figure A.9 | Comparison of difference spectra of membranes with and without ABCB10 induced by MgATP and MgATP/biliverdin addition. |
| Figure A.10 | Comparison of difference spectra for the futile cycle of ABCB10 to the simulated IR difference spectrum of adenylate kinase activity. |
| Table A.2 | Assignment of IR difference signals of ATP addition to full-length ABCB10. |
| Table A.3 | Assignment of IR difference signals of ABCB10-NBD upon caged-ATP photolysis. |
| Supplementary Methods A.1 | Structure prediction of ABCB10-NBD dimers. |
| Supplementary Methods A.2 | Structure optimization by QM/MM calculations. |

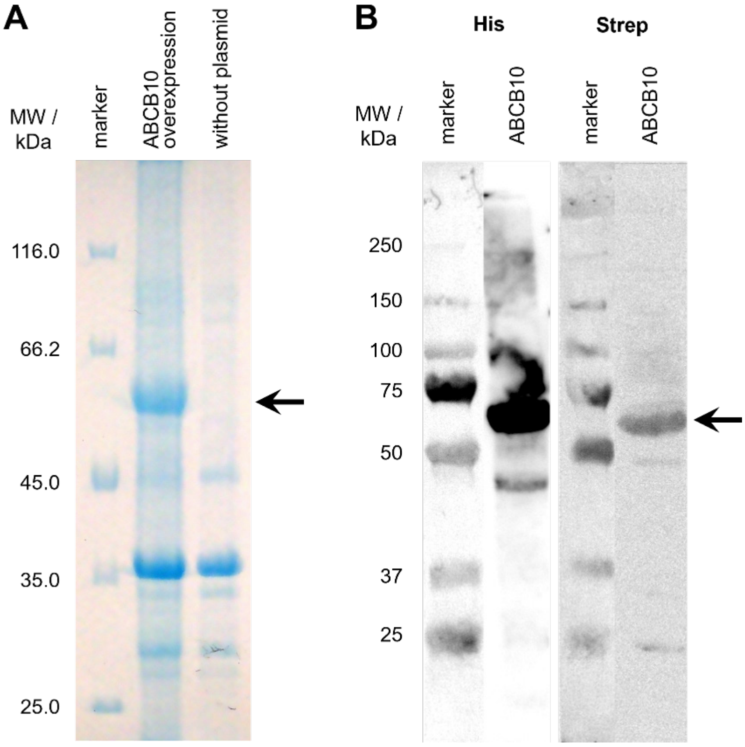


**Figure A.1. SDS-PAGE and Western blot analysis of ABCB10 membrane fragments.** (A) The SDS-PAGE analysis of the ABCB10 membrane fragments shows a prominent band slightly below the marker band at 66.2 kDa in agreement with the molecular weight of 67 kDa for ABCB10. Comparison to membrane fragments isolated with the same procedure from *E. coli* cells but grown without the corresponding plasmid highlights the overexpression of ABCB10 in the investigated sample. (B) Western Blots with antibodies directed against the N-terminal $His_6$-tag and against the Strep-Tactin horseradish peroxidase conjugate binding the C-terminal Strep-tag of the protein confirm that the band at approx. 60 kDa is full-length ABCB10.

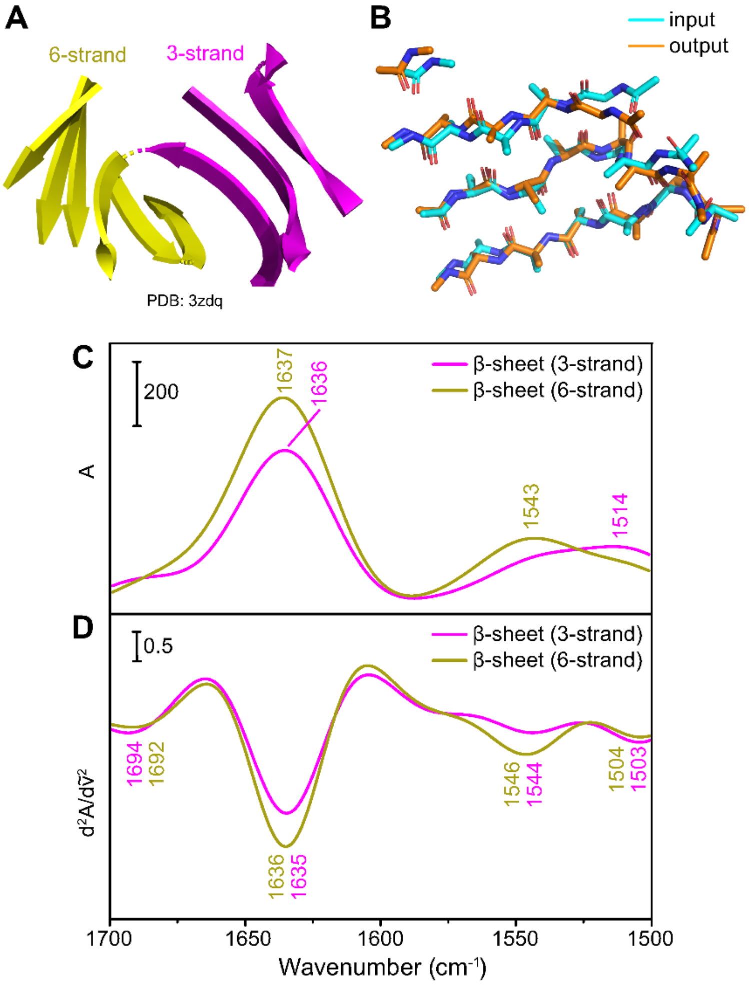


**Figure A.2. IR absorption of the ABCB10 β-sheet by quantum chemical calculations.** (A) The structure of the β-sheet of apo-ABCB10 was extracted from the crystal structure [1] for the calculations with density functional theory. The 3-strand and the 6-strand β-sheet were calculated separately, because no vibrational coupling is expected to occur between them. (B) Amino acid residues were replaced by alanine and the dihedral angles between two $C_\alpha$ atoms were fixed. The structure was optimized and the vibrational frequencies were calculated using the functional rBP86 and the basis set 6-31g* with water as the solvent in the polarizable continuum model in Gaussian 16 [2]. The optimization did not lead to major structural changes, because only small deviations are found between the input and output structure of the 3-strand β-sheet. (C) The resulting frequencies of the amide vibrations were broadened with Gaussians with a FWHM of 40 $cm^{-1}$. The maximum of amide I absorption is located at 1637 $cm^{-1}$ for the 6-strand β-sheet and at 1636 $cm^{-1}$ for the 3-strand β-sheet, respectively. (D) The second derivative was calculated to reveal the additional amide I component at 1692 $cm^{-1}$ for the 6-strand β-sheet and at 1694 $cm^{-1}$ for the 3-strand β-sheet, respectively. These calculations indicate that both β-sheets have similar absorption frequencies in apo-ABCB10, which match the experimental values (Fig. 2C).

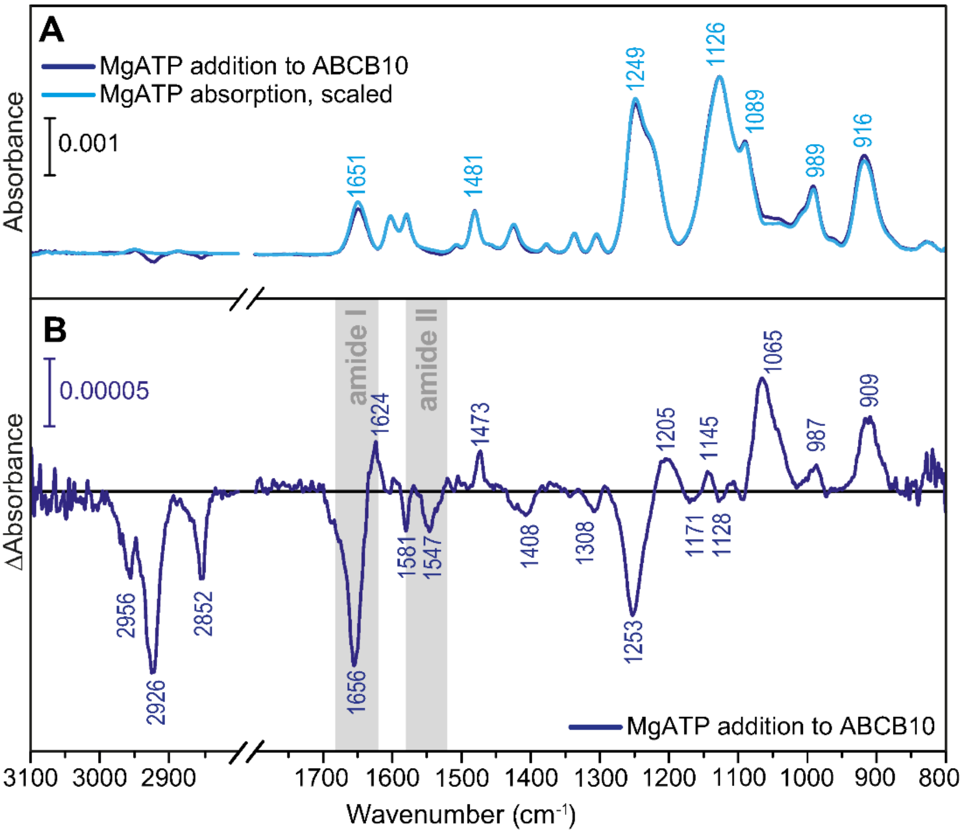


**Figure A.3. Procedure to generate the IR difference spectrum for ATP addition to full-length ABCB10.** (A) Absorption spectra of the addition of 4 mM ATP to ABCB10 show predominantly bands of ATP in solution, especially $\nu_{as}(\alpha\text{-}PO_2^-/\beta\text{-}PO_2^-)$ at 1249 $cm^{-1}$ and $\nu_{as}(\gamma\text{-}PO_3^{2-})$ at 1126 $cm^{-1}$ [3]. (B) Difference spectra of ABCB10 induced by ATP addition were isolated by subtracting the contributions of ATP in solution. Difference signals were resolved in the amide I and II region, in the lipid region at above 2800 $cm^{-1}$ and in the phosphate region below 1400 $cm^{-1}$.

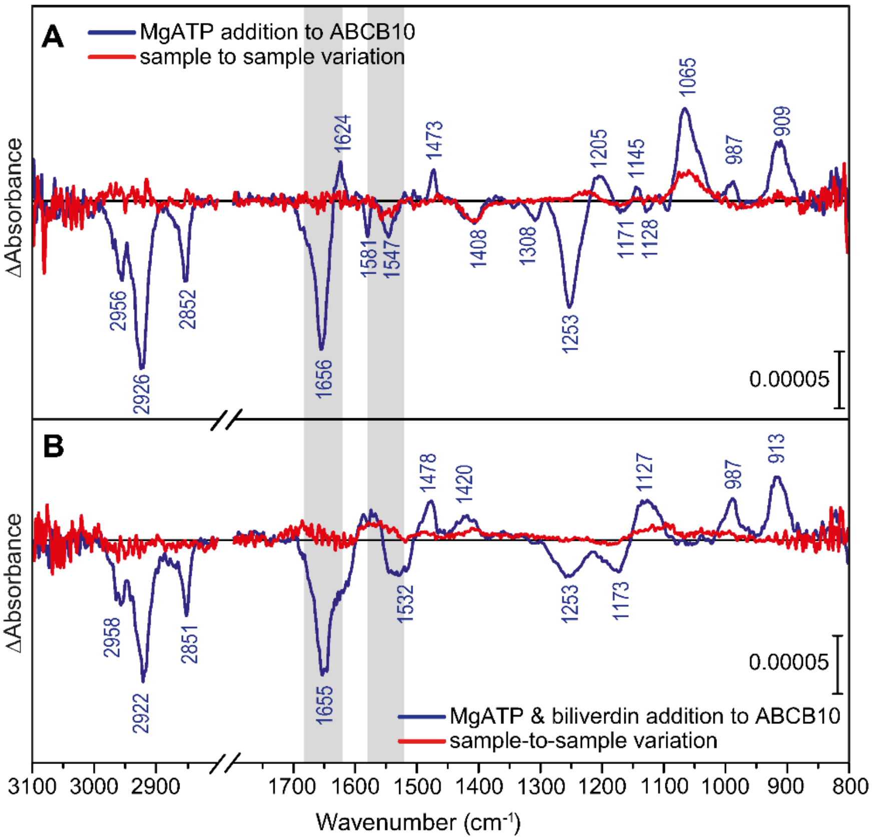


**Figure A.4. Sample-to-sample variation for the perfusion-induced addition of ATP and ATP/biliverdin to ABCB10.** The data were separated into two independent sets of three to four sample preparations and the sample-to-sample variation was calculated by subtracting the two sets of difference spectra from each other. (A) The sample-to-sample variation for the ATP addition to ABCB10 shows that all difference signals, with the exception of the signal at 1408 (−) $cm^{-1}$, are significant. The signal at 1065 (+) $cm^{-1}$ varies in intensity between the different sample preparations but is still significant. (B) For the addition of ATP/biliverdin to ABCB10, all difference bands are significant with the exception of the signal at 1575 (+) $cm^{-1}$.

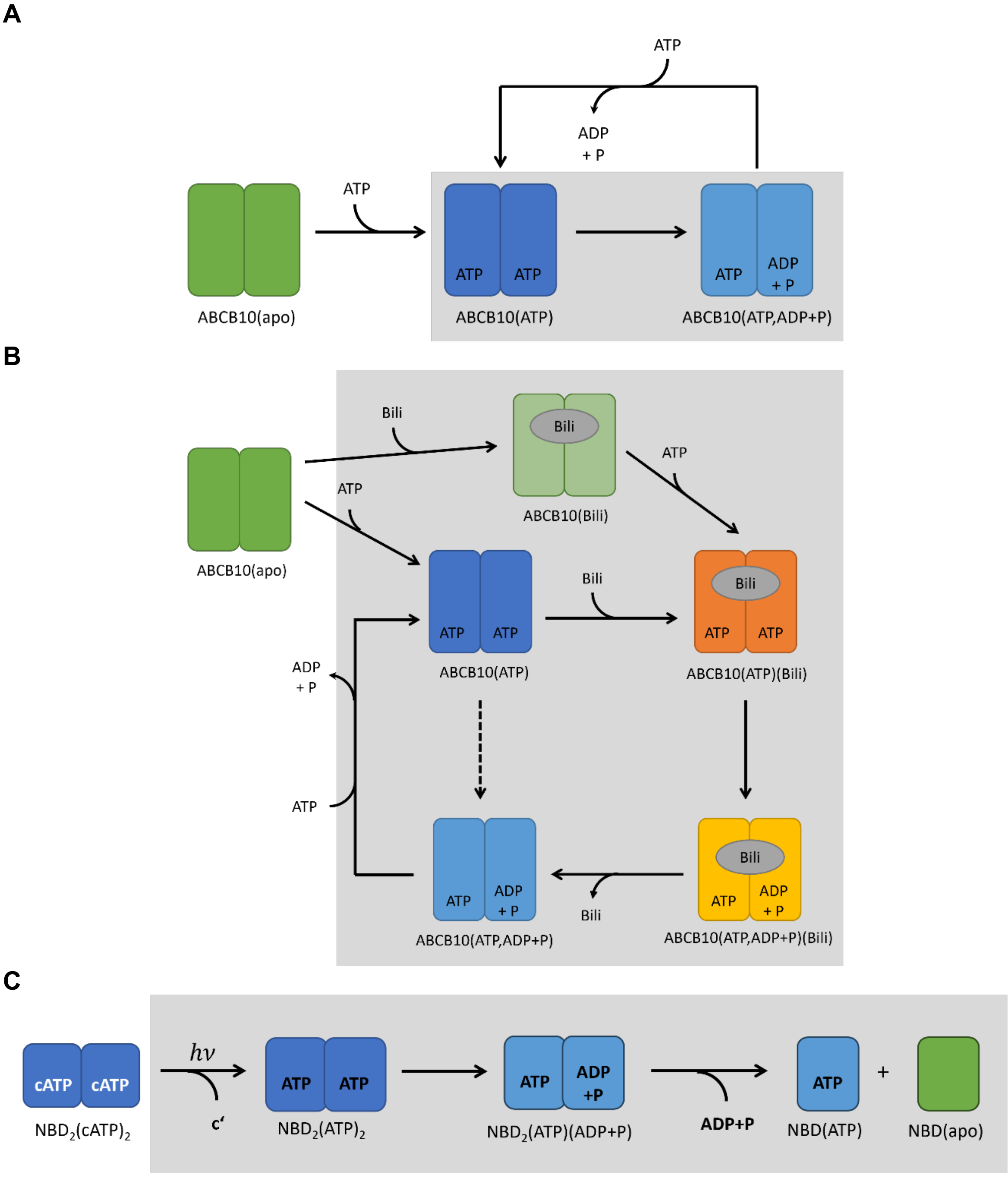


**Figure A.5. Schemes highlighting the different species contributing to the IR difference spectra.** Species marked in grey can be formed when the transporter is activated by adding ATP or ATP/biliverdin or by photolytically releasing ATP. (A) In the perfusion-induced measurements of futile cycles, ATP is added to apo-ABCB10. ATP-bound ABCB10 is formed, which then hydrolyses ATP at one NBD to form protein-bound ADP and phosphate. These species are replaced by free ATP to restart the cycle. (B) In the full transport cycles, either ATP or biliverdin binds first. Different biliverdin-bound states of the transporter can be detected in addition to the states observed in the futile cycles. Moreover, altered reaction kinetics result in different ratios of the various species. (C) In the measurements of ABCB10-NBD with caged ATP, it is assumed that experiments start in the caged ATP-bound state. After the photolysis, the nitrosoacetophenone photoproduct c’ is released, upon which the ATP-bound and ADP/phosphate-bound states are formed consecutively. Finally, the free NBD is formed by release of ADP and phosphate.

**Table A.1. Species contributing as positive and negative signals to the IR difference spectra.**
For the futile cycles of ABCB10 (Fig. A.2A), unbound ADP and phosphate are not visible because they are washed away during the experiment. Unbound ATP contributes negatively because a scaled absorption spectrum of ATP is subtracted to reveal the difference bands of ABCB10. The number of unbound ATP is equal to the sum of bound ATP and ADP.

For the full transport cycles (Fig. A.2B), additional biliverdin species might be visible with free biliverdin contributing negatively because the absorption of free biliverdin is subtracted from the difference spectrum.

For the photolysis spectra of ABCB10-NBD (Fig. A.2C), the spectrum of caged ATP (cATP → ATP + c’) in solution is subtracted, leading to a negative contribution of uncaged ATP and a positive contribution of caged ATP in solution. Free phosphate contributes to the double difference spectrum because there is no perfusion.

Species listed in parentheses are those that, in principle, could have been observed but were not observed for ABCB10/ABCB10-NBD under our experimental conditions. For example, the ATP-bound states were not observed because ATP hydrolysis is faster than the measurement.

| | negative | positive |
|---|---|---|
| **ABCB10**<br>**futile cycles with ATP**<br>***minus***<br>**ATP in solution** | ABCB10(apo)<br><br><br>ATP | (ABCB10·ATP)<br>ABCB10·ADP·P<br>ABCB10(post) |
| **ABCB10**<br>**full transport cycles**<br>**with ATP / biliverdin**<br><br>***minus***<br><br>**ATP / biliverdin in**<br>**solution** | ABCB10(apo)<br><br><br><br><br><br>ATP<br>(biliverdin) | (ABCB10·ATP)<br>ABCB10·ADP·P<br>ABCB10(post)<br>(ABCB10·ATP·biliverdin)<br>(ABCB10·ADP·P·biliverdin)<br>(ABCB10·biliverdin) |
| **ABCB10-NBD**<br>**with caged ATP**<br>**photolysis**<br><br>***minus***<br><br>**caged ATP photolysis**<br>**in solution** | NBD·cATP<br><br><br><br><br><br><br>ATP<br>c‘ | NBD-ATP<br>(NBD(post)·ADP·P)<br>NBD(post)·ADP<br>P<br>(NBD(post))<br>(ADP)<br><br>cATP |

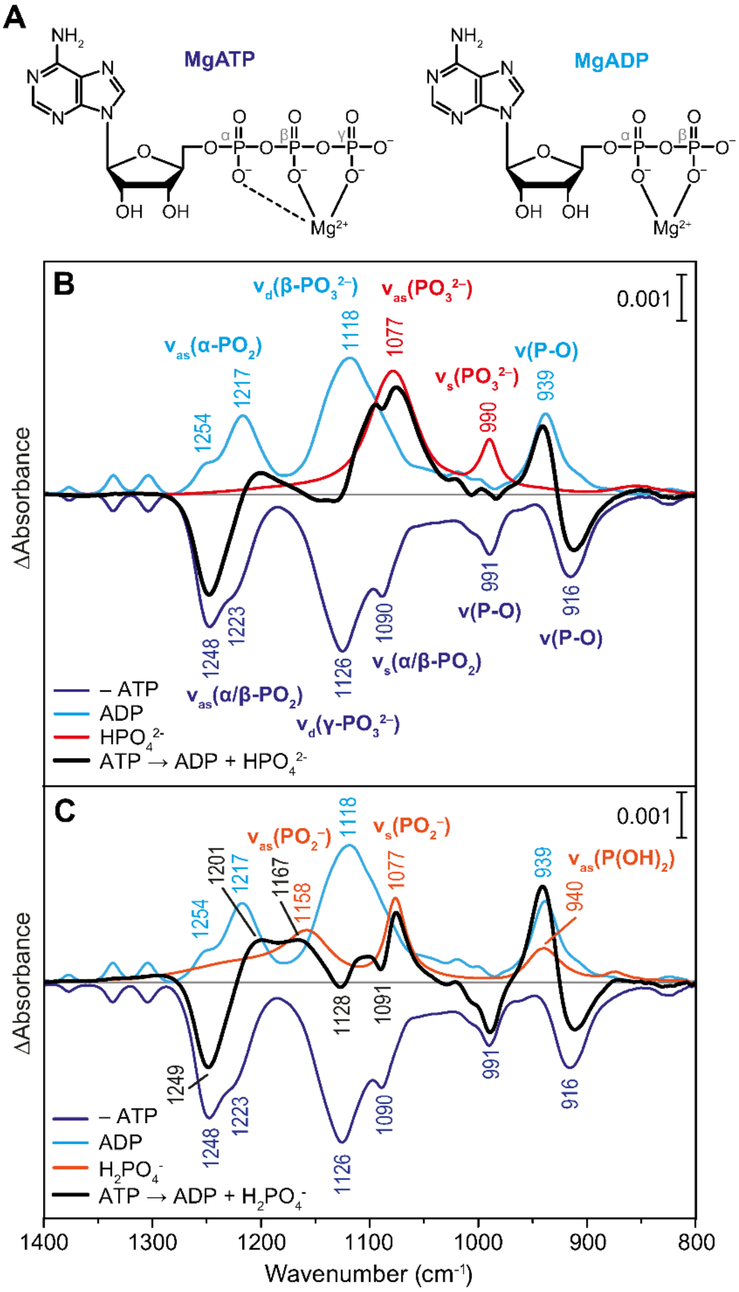


**Figure A.6. IR difference spectra of ATP hydrolysis in solution generated from an appropriate combination of experimental absorption spectra of the isolated compounds.** (A) Molecular structures of ATP and ADP visualize the binding mode of $Mg^{2+}$ and the protonation state at the experimental pH 7.8 [3]. (B) ATR-IR absorption spectra were recorded of ATP, ADP, and hydrogen phosphate in the presence of $Mg^{2+}$ at pH 7.8. The absorption spectra were used to simulate a difference spectrum of ATP hydrolysis in solution. (C) To distinguish between the two possible protonation states of the phosphate product, the IR difference spectrum of ATP hydrolysis was simulated using an ATR-IR absorption spectrum of $KH_2PO_4$ in water. Although both phosphate species absorb at 1077 $cm^{-1}$, the difference spectra in (B) and (C) differ significantly. Especially, formation of $H_2PO_4^-$ leads to a positive contribution of $ν_{as}(PO_2^-)$ at 1167 $cm^{-1}$, which is not found in the IR difference spectra of ABCB10 (Fig. 3). This comparison indicates that the predominant species observed for ABCB10 is $HPO_4^{2-}$. Band assignments for ATP and ADP are taken from Takeuchi *et al.* [3] and assignments for phosphate from VandeVondele *et al.* [4].

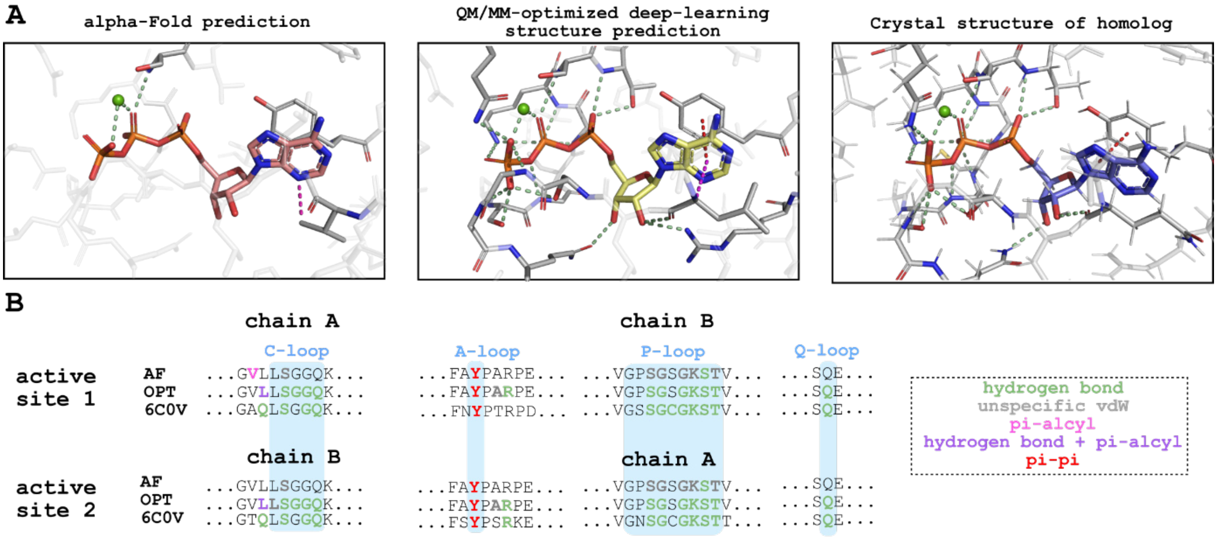


**Figure A.7. Comparison of ATP binding in a modeled ABCB10-NBD dimer structure, in an AlphaFold3-based ABCB10 structure, and in the cryo-EM structure of the homologous ABCB1.** (A) The binding of ATP in the active site 1 from a structure obtained by an AlphaFold3 prediction (left), a deep-learning structure prediction after QM/MM optimization (middle) and, for reference, the cryo-EM structure of the homologous ATP-bound, outward-facing human ABCB1 (right) are shown. Dashed lines visualize contacts detected by a contact analysis using kontakeUR [5]. (B) A sequence alignment of the binding motifs is shown with the detected contacts highlighted regarding the type of contact. Contacts apart from these regions were not detected.

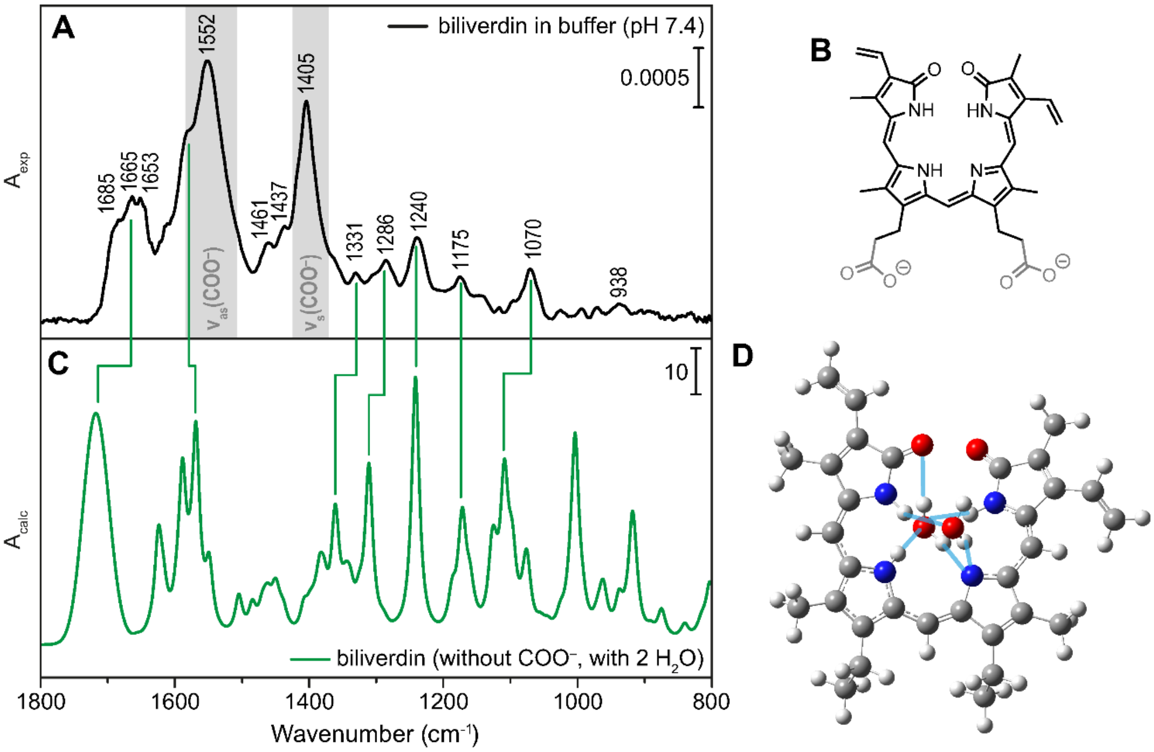


**Figure A.8. IR absorption spectrum of biliverdin with assignments from quantum chemical calculations.** (A) Biliverdin in aqueous solution at pH 7.4 shows a characteristic signal pattern including two strong absorption bands at 1552 and 1405 $cm^{-1}$ which result from the stretching modes of the two carboxylate groups [6]. (B) The structural formula of biliverdin shows the carboxylates (highlighted in gray) which were omitted in the calculations. (C) Quantum chemical calculations were performed on the biliverdin molecule without carboxylates and with two water molecules forming hydrogen bonds to the amide groups using density functional theory with the functional rB3LYP and the basis set 6-311+g(2d,p) without empirical dispersion correction and without solvation in Gaussian 16 [2]. The resulting vibrational frequencies were scaled by a factor of 0.98 at above 1400 $cm^{-1}$ and broadened with Gaussians with a FWHM of 14 $cm^{-1}$ (40 $cm^{-1}$ for the amide vibrations). The experimental absorption bands at 1685, 1665, and 1653 $cm^{-1}$ are accordingly assigned to the amide groups of biliverdin. (D) Geometry optimization leads to a bent structure of the molecule stabilized by hydrogen bonds with the two water molecules (highlighted in blue).

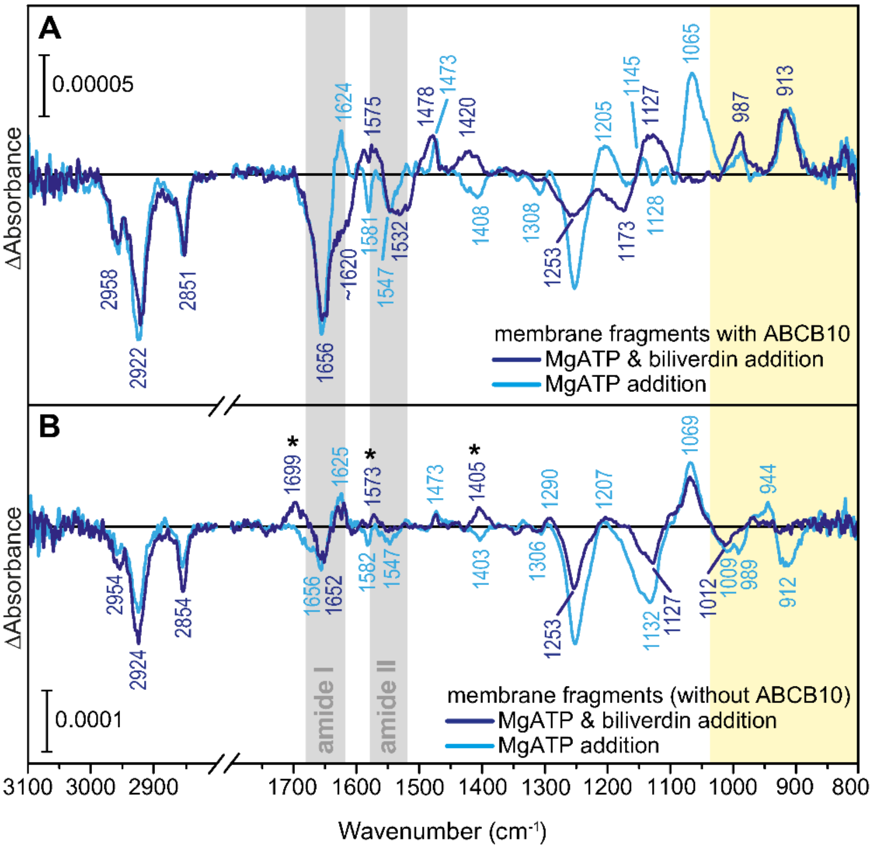


**Figure A.9. Comparison of difference spectra of membranes with and without ABCB10 induced by MgATP and MgATP/biliverdin addition.** (A) Difference spectra induced by MgATP and MgATP/biliverdin addition to membrane fragments with overexpressed ABCB10 were reproduced from Fig. 6B. (B) Membrane fragments were isolated from *E. coli* cells lacking the plasmid that encodes ABCB10. An ATPase activity of (14.5 ± 1.4) nmol phosphate / (mg protein min) was determined at 20 °C for these membrane fragments caused by the natural ATPases in the bacterial membrane. Accordingly, a difference spectrum was recorded upon MgATP addition that shows the signature of ATP hydrolysis. However, this difference spectrum clearly differs from that with ABCB10. Bands for ATP hydrolysis show a different pattern (in particular in the spectral area marked in yellow) and the shift of the phosphate band is less pronounced than with ABCB10. Additionally, the band at 1656 (+) $cm^{-1}$ is much smaller in the absence of ABCB10. Upon MgATP/biliverdin addition, the difference spectrum is similar to that of MgATP addition, only small changes take place in the phosphate region. In contrast, biliverdin causes strong and characteristic changes in the difference spectrum in the presence of ABCB10, especially a complete loss of the phosphate band. Biliverdin absorption bands (marked with a black asterisk) are only visible in the absence of ABCB10, demonstrating that biliverdin is accumulated and is not transported. Only the difference bands of lipid tails show a similar intensity in both samples when normalized to the bands for ATP hydrolysis at 1253 (-) $cm^{-1}$.

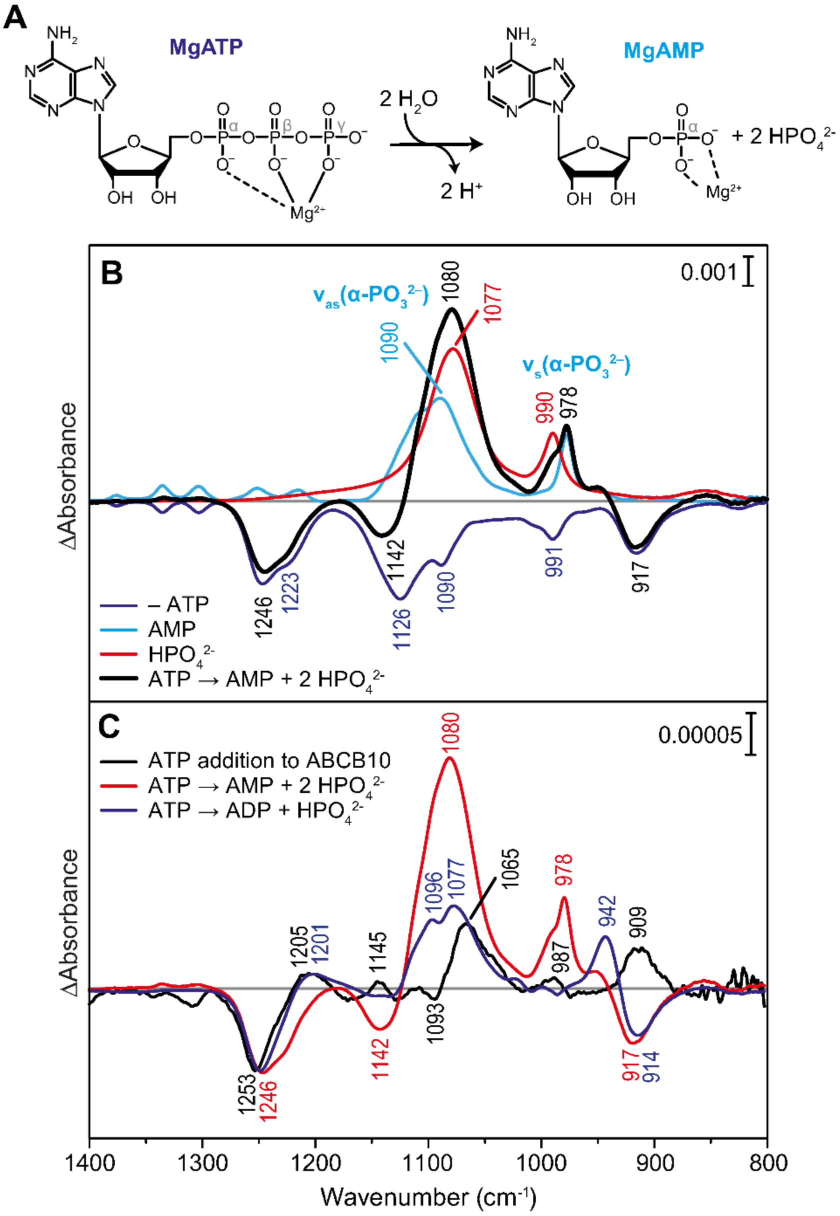


**Figure A.10. Comparison of difference spectra for the futile cycle of ABCB10 to the simulated IR difference spectrum of adenylate kinase activity.** (A) The overall reaction for adenylate kinase activity is shown. First, ATP is hydrolyzed to ADP and phosphate. In a second step, two molecules of ADP are converted to ATP and AMP, leading to the given total stoichiometry [7]. (B) ATR-IR absorption spectra were recorded of ATP, AMP, and $HPO_4^{2-}$ in the presence of $Mg^{2+}$ at pH 7.8. The absorption spectra are combined to simulate a difference spectrum of the adenylate kinase reaction. (C) Comparison to the IR difference spectrum of ATP addition to ABCB10 shows that the observed difference signals are best explained by the hydrolysis of ATP to ADP rather than to AMP. Especially, the missing marker bands of AMP at 1090 and 978 (+) $cm^{-1}$ highlight that adenylate kinase activity was not observed.

**Table A.2. Assignment of IR difference signals of ATP addition to full-length ABCB10.** Band positions at 20 °C are marked in blue and band positions at 37 °C in red. Spectra are shown in Fig. 3B and 3C.

| **Wavenumber $\tilde{\nu}/cm^{-1}$** | | **Species** | **Assignment** |
|---|---|---|---|
| **negative** | **positive** | | |
| 2956 / 2959 | | lipid tails | $\nu_{as}(CH_3)$ [8] |
| 2926 / 2928 | | | $\nu_{as}(CH_2)$ [8] |
| 2852 / 2855 | | | $\nu_s(CH_2)$ [8] |
| 1741 | | lipid heads | $\nu(C=O)$ [8] |
| 1656 | | α-helix | amide I [9] |
| | 1624 / 1622 | β-sheet | |
| 1581 | | β-sheet | amide II [9] |
| 1547 / 1544 | | α-helix | |
| | 1473 / 1471 | | |
| 1408 | | | |
| | 1336 | | |
| 1308 | | | |
| 1253 | | ATP (solution) | $\nu_{as}(\alpha\text{- \& }\beta\text{-}PO_2)$ [3] |
| | 1205 | ADP (bound) | $\nu_{as}(\alpha\text{-}PO_2)$ [10] |
| 1171 | | | |
| | 1145 | | |
| 1128 | | ATP (solution) | $\nu_{as}(\gamma\text{-}PO_3^{2-})$ [3] |
| | 1065 | phosphate (bound) | $\nu_{as}(PO_3^{2-})$ [4] |
| 990 | | ATP (solution) | $\nu(P\text{-}O)$ [3] |
| | 987 | phosphate (bound) | $\nu_s(PO_3^{2-})$ [4] |
| | 963 | ADP (bound) | $\nu(P\text{-}O)$ [3] |
| | 909 | ADP (bound) | $\nu(P\text{-}O)$ [3] |
| 908 | | ATP (solution) | $\nu(P\text{-}O)$ [3] |

**Table A.3. Assignment of IR difference signals of ABCB10-NBD upon caged-ATP photolysis.** The corresponding spectrum is shown in Fig. 4B.

| **Wavenumber $\tilde{\nu}/\mathrm{cm}^{-1}$** | | **Species** | **Assignment** |
|---|---|---|---|
| **negative** | **positive** | | |
| | 1669 | loop | amide I [9] |
| 1660 | | loop | |
| | 1653 | α-helix | |
| 1628 | | β-sheet | |
| | 1609 | | |
| 1599 | | | amide II [9] |
| | 1581 | | |
| 1513 | | | |
| | 1361 | | |
| 1341 | | | |
| 1266 | | ATP (solution) | $\nu_{as}(\alpha\text{- \& }\beta\text{-}PO_2)$ [3] |
| 1253 | | | |
| | ~1220 | ADP (bound) | $\nu_{as}(\alpha\text{-}PO_2^{-})$ [3] |
| | 1216 | ATP (bound) | [10] |
| 1192 | | | |
| | 1157 | ATP (bound) | [10] |
| 1134 | | ATP (solution) | $\nu_{as}(\gamma\text{-}PO_3^{2-})$ [3] |
| | 1119 | ADP (bound) | $\nu_{as}(\beta\text{-}PO_3^{2-})$ [3] |
| 1105 | | | |
| 1084 | | | |
| | 1074 | phosphate (solution) | $\nu_{as}(PO_3^{2-})$ [4,10] |
| 1015 | | | |
| 997 | | | |
| | 983 | | |
| | 934 | ADP | $\nu(P\text{-}O)$ [3] |
| 905 | | ATP (solution) | $\nu(P\text{-}O)$ [3] |

### Supplementary Methods A.1. Structure prediction of ABCB10-NBD dimers.

A structural model of the dimerized ABCB10-NBDs in complex with ATP and a magnesium ion was generated using a deep learning-based structure prediction. A total of ten distinct dimeric structural models were predicted, generating five models with Chai-1 [11] and five models with Boltz-1 [12], respectively. The sequence for the prediction is the same as the one used in the experiments.

To ensure an accurate structural representation of the nucleotide-binding site and the overall dimer interface, the cryo-EM structure of a homologous human ABCB1 transporter in an NBD-dimerized, ATP-bound, outward-facing conformation (PDB: 6C0V) was used as a basis for evaluating the predictions [13]. Because all predicted structures exhibited a highly conserved active-site conformation, the root-mean-square deviation (RMSD) relative to the homologous ABCB1 template structure was utilized as the primary criterion for selecting the most suitable model. For each individual monomer, an active-site RMSD was calculated based on the $C\alpha$ atoms of all amino acids located within a 15 Å radius of the ATP ligand. Additionally, a global RMSD was computed using all $C\alpha$ atoms across the entire dimeric structure. To perform a qualitative assessment and comparison of the predicted models, the three resulting RMSD values (two active-site RMSDs and one global RMSD) for each model were summed up to yield a composite score. The structural prediction exhibiting the lowest composite score was selected as the starting geometry for the subsequent modeling steps.

To ensure the correct conformation and coordination geometry of the ligand, the predicted ATP molecules and magnesium ions were replaced with their counterparts from the homologous human ABCB1 cryo-EM structure. For this purpose, the nucleotide-binding pocket of the ABCB1 template was superimposed onto the corresponding region of the predicted model via a rigid-body pair-fit alignment based on amino acids making contact in both the homolog and the prediction. The following amino acids are considered in the homolog: Y401, S429, G428, K433, S434, Y435, Q575, S1177, G1179, Q1180 (active site 1) and G533, G534, Y1044, R1047, S1072, K1076, S1077, Y1078, Q1118 (active site 2). The respective residues are considered in the prediction. Following this structural alignment, the coordinates of the predicted MgATP complex were replaced by the one of the cryo-EM structure. This alignment and replacement procedure was performed independently for both catalytic binding pockets of the homodimer.

Since no structural homolog of an ABC transporter captured in the $ADP+P_i$ intermediate state was available, the model was generated by manually cleaving the coordinates of the ATP molecule into ADP and $HPO_4^{2-}$, following the structural rationale described by Xia, Rudack, *et al.* [14].

### Supplementary Methods A.2. Structure optimization by QM/MM calculations.

All three structural geometries resulting from the prediction approach described above were refined using a multi-step energy minimization protocol combining classical force field methods and hybrid quantum mechanics/molecular mechanics (QM/MM) calculations. First, the system underwent force field-based energy minimization using the BFGS algorithm employing the Amber84 force field.

All following described steps of system preparation and force-field minimization were performed using their implementations in the MAXIMOBY software package (CHEOPS, Germany, version 2026). Amino acid protonation states were assigned based on local $pK_a$ calculations. Water molecules of the first and second solvation sphere were placed using a solvation algorithm based on the hydrogen-bond-directed approach. System protonation, solvation, and initial energy minimization were performed using the MAXIMOBY software package (CHEOPS, Germany, version 2026). To ensure compatibility with the AMBER84 force field, partial atomic charges for ATP were determined via Restricted Hartree-Fock (RHF/STO-3G) calculations of the Electrostatic Potential (ESP) charges, adhering to the standard procedure described in the original AMBER publication [15]. The partial charge distribution was subsequently generalized using the global fit algorithm. Within the RHF calculation, ATP was prepared in its fully deprotonated state with a net charge of -4, while the coordinated magnesium ion has a charge of +2. Each magnesium ion is specifically coordinated by two additional water molecules, ensuring an octahedral coordination with the $\beta$- and $\gamma$-phosphate and two coordinating amino acids. The RHF calculations were performed for ATP and ADP+$P_i$ together with the magnesium ion, excluding the coordinating water molecules and amino acid residues.

Subsequently, the force field-minimized structures were subjected to advanced QM/MM optimization to refine the electronic configuration of the catalytic center. These calculations were executed utilizing the QM/MM coupling algorithm implemented in the ORCA software package (version 6.0.1) [16]. The ligand (ATP or ADP and phosphate) and magnesium ion were treated on a quantum mechanical level, while the rest of the system was treated on a molecular mechanical level. To allow for sufficient structural relaxation, an active (MM) region was defined, encompassing all residues within a 5.0 Å radius of the QM region. All remaining protein and solvent atoms were kept frozen at their positions to maintain the overall scaffold integrity. While the MM region was handled with the AMBER force field, the QM region was treated at the PBE/6-31+G* level of theory. The D4 dispersion correction was applied to accurately capture non-bonded interactions within the binding pocket and the Resolution of Identity (RI) approximation with AutoAux auxiliary basis sets was utilized to accelerate electronic structure calculations. The TightSCF criterion was employed to ensure convergence. The geometry was considered optimized when the standard ORCA convergence criteria for gradients and displacements (NormalOpt) were met.
